# The neuronal membrane periodic skeleton is mechanosensitive and triggers mechanotransduction

**DOI:** 10.64898/2026.12.21.774585

**Authors:** Xuesi Zhou, Théo Dudon, Filipe Nunes Vicente, Maureen Cercy, Sophie Daburon, Daniel Choquet, Jean-Baptiste Trebbia, Anna Brachet, Brahim Lounis, Grégory Giannone

## Abstract

Axons experience mechanical forces during development, movement, plasticity, and injury, yet how the axonal cytoskeleton senses and transduces these forces at the molecular level remains unknown. The membrane periodic skeleton (MPS), with its spectrin-actin scaffold and signal transduction proteins, harbors the molecular architecture to couple mechanics and signaling. Combining controlled axonal stretching with super-resolution microscopy, we demonstrate that the MPS is a genuine mechanosensor and mechanotransducer. Spectrin tetramers act as molecular shock absorbers, reversibly unfolding at physiological strain rates, while faster, traumatic stimuli cause irreversible plastic deformation through spectrin-actin bond rupture and loss of periodicity. Beyond protein deformation, mechanical stimuli trigger reversible adducin dissociation from actin rings, demonstrating that the MPS is a mechanosensitive scaffold with reversible force-induced reorganization. In the presence of insulin, mechanical stimulation drives mechanotransduction through a βII-spectrin-dependent ERK signaling mechanism, inducing rapid MPS remodeling. Thus, the MPS functions as a strain-rate-sensitive scaffold that integrates mechanical and biochemical signals to protect axonal integrity and trigger axonal plasticity.

## Introduction

Mechanical forces regulate cellular functions across physiological and pathological processes (*1*, *2*). Mechanisms of cellular mechanosensation and mechanotransduction are dictated by the molecular architecture and composition of macromolecular complexes (*1*, *3*). For example, integrin adhesions are organized into functional nanolayers (*4*) in which force transduction between integrin and actin layers triggers talin unfolding, exposing vinculin-binding sites (*5*, *6*). In contrast, caveolae buffer membrane tension through force-dependent flattening (*7*) and release of caveolin scaffolds that modulate signaling proteins (*8*). Mechanosensing is central for regulating physiological neuronal functions, including neuronal development (*9*), aging (*10*) and synaptic transmission (*11*), as well as pathophysiological events such as traumatic brain injury and neurodegeneration (*2*, *12*, *13*). Neurons share mechanosensors with non-neuronal cells, such as PIEZO channels (*14*, *15*) and integrins (*16*). However, their complex and polarized morphology may require specialized molecular architectures for mechanosensing and mechanotransduction. In axons and dendrites, the spectrin-actin cytoskeleton forms the membrane periodic skeleton (MPS) (*17–20*), a ∼190-nm array of actin rings interconnected by spectrin tetramers beneath the plasma membrane. The MPS serves as a scaffold for actin-binding proteins, adhesion molecules, ion channels, and signaling proteins (*19–23*). The periodic architecture and molecular composition of the MPS provide essential properties for mechanosensing and mechanotransduction (*24*), nevertheless these processes and their molecular basis remain unknown. Yet the axonal MPS withstands diverse mechanical forces. Spectrin tetramers maintain tension even at rest (*25*). Organelle trafficking triggers local deformations that require reversible adjustments in ring diameter (*26–28*). Movements during organism locomotion generate strains along axons (*29*, *30*). In addition, neighboring brain cells including postsynaptic terminals (*11*, *31*) and microglia (*32*) impose local deformations. Structurally, the periodic alignment of spectrin tetramers with the axonal axis (*17*), together with actin-binding proteins like adducin (*17*, *33*) and myosin II (*26–28*), provides optimal architecture to respond to mechanical stress. Under force, αβ-spectrin tetramers can increase their length through extension (*24*) and unfolding of spectrin repeats, as demonstrated both in vitro with purified spectrin domains (*34*, *35*) and in erythrocytes (*36*). Axonal force measurements combined with theoretical modeling (*37*), and molecular dynamics (*38*), indicate that spectrin unfolding enables the MPS to act as a tension buffer in axons. The MPS also organizes signaling proteins (*22*, *39*, *40*), including established mechanosensors in non-neuronal cells like Src tyrosine kinase (*41*), Myosin II (*42*) and formin (*43*), suggesting potential for mechano-transduction events. However, the mechanical response of the MPS in axons remains unexplored at the molecular level. We therefore probed nanoscale MPS mechanosensing and mechanotransduction using controlled axonal stretching combined with super-resolution microscopy.

## Results

### Mechanical Stimuli Trigger Reversible Spectrin Unfolding in the Axonal MPS

We used our recently developed cell stretching device compatible with super-resolution microscopy (*6*, *44*), based on an ultra-thin elastic substrate (10 μm) of polydimethylsiloxane (PDMS) sliding on glass with glycerol lubrication (Fig. 1A). This maintains the optical properties required for super-resolution while enabling controlled mechanical stimulations. We adapted this system for long-term neuronal cultures, and confirm that neurons develop normally on PDMS for more than 14 days (Supplementary Fig. 1). Astrocyte proliferation was controlled to ensure direct axonal adhesion to the substrate while maintaining neuronal health. Experiments were performed at 6 days in vitro (DIV6), when STORM imaging (*17*) of endogenous βII-spectrin C-terminus revealed a uniformly assembled MPS along axons (Fig. 1B) (*45*) and the device maintains optimal stretching performance.

**Fig. 1.**
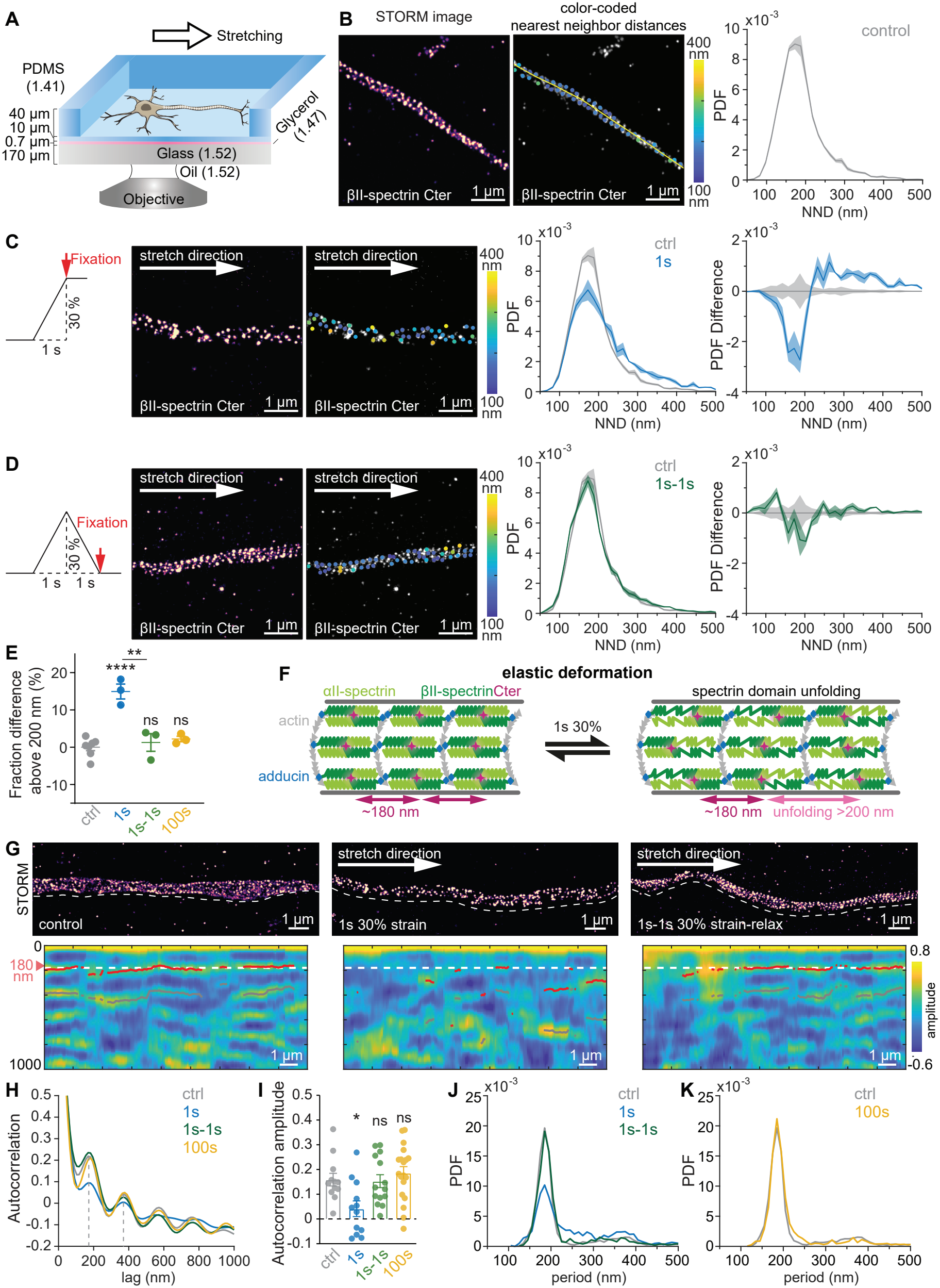
Mechanical Stimuli Trigger Reversible Spectrin Unfolding in the Axonal MPS. **(A)** Schematic of the stretching device for super-resolution microscopy (side view), composed of a thin PDMS membrane (10 μm) that slides on glycerol-lubricated (0.7 μm) glass (170 μm) supported by a thick elastomer frame (40 μm). Optical properties for super-resolution imaging are maintained while a piezo motor controls uniaxial stretch protocols (white arrows). **(B)** STORM image of βII-spectrin in unstretched DIV6 hippocampal neuron on stretching device (left). βII-spectrin immunostained with C-terminus antibody. Colormap of spectrin nearest-neighbor distances (NNDs) for detected clusters along axon direction (yellow line) (middle). Distribution of βII-spectrin NNDs (right, gray) normalized to probability density function (PDF). Data are presented as mean ± s.e.m. across independent experiments (N = 7 independent experiments; n = 12 fields of view; 15650 clusters). **(C)** STORM image of βII-spectrin in axon fixed immediately after 1s 30% strain (left). Colormap of spectrin NNDs (middle left). Distribution of βII-spectrin NNDs for unstretched (gray) and stretched (blue) axons (middle right). Fractional change in spectrin cluster NNDs, expressed as difference between mean of stretched and unstretched axons (right). Stretch direction is horizontal (white arrow). Data: mean ± s.e.m. across independent experiments (N = 3 independent experiments; n = 12 fields of view, 7540 clusters). **(D)** Same as (C), but for axons fixed after 1s 30% strain followed by 1s relaxation (green). Data: mean ± s.e.m. across independent experiments (N = 3 independent experiments; n = 14 fields of view, 9712 clusters). **(E)** Fraction of spectrin cluster NNDs above 200 nm for unstretched (gray), 1s 30% strain (blue), 1s-1s 30% strain-relaxation (green), and 100s 30% strain (yellow). Pvalues from one-way ANOVA statistical test: ctrl vs. 1s Pvalue <0.0001 ****; ctrl vs. 1s-1s Pvalue=0.9914; 1s vs. 1s-1s Pvalue=0.0011**; ctrl vs. 100s Pvalue=0.9126. Interdistance analysis yielded the same results (Supplementary Fig. 5). **(F)** Schematic showing reversible elastic deformation of spectrin tetramers induced by 1s 30% strain, as evidenced by the reversible increase in the fraction of spectrin cluster NNDs > 200 nm, the reversible decrease in autocorrelation amplitudes, and the reversible increase in MPS period. **(G)** STORM images of βII-spectrin (top) and corresponding sliding autocorrelation analysis (2 µm segments) (bottom) for unstretched (left), 1s 30% strain (middle), and 1s-1s 30% strain-relaxation (right). Autocorrelation maps: x-axis (axon segments), y-axis (lag distance (nm)), color encodes amplitude. Detected periodic segments (see methods) are highlighted by red lines (first period) and gray lines (second period). The expected 180-nm MPS period (white dashed line). Stretch direction is horizontal (white arrow). **(H)** Averaged autocorrelation curves of βII-spectrin distributions from all axonal sliding segments across all cells for unstretched neurons (gray), 1s 30% strain (blue), 1s-1s 30% strain-relaxation (green), and 100s 30% stretch (yellow). Autocorrelation analysis was performed on the same cells as NND analysis, N and n are indicated above. **(I)** Average autocorrelation amplitudes measured from the averaged autocorrelation curves for each field of view. Autocorrelation analysis was performed on the same cells as NND analysis, N and n are indicated above. Data: mean ± s.e.m. of individual fields of view. Pvalues from Mann-Whitney statistical test: ctrl vs. 1s Pvalue=0.0121 *; ctrl vs. 1s-1s Pvalue=0.5952; ctrl vs. 100s Pvalue=0.2873. **(J)** Distribution of βII-spectrin autocorrelation period for unstretched neurons (gray), 1s 30% strain (blue), and 1s-1s 30% strain-relaxation (green). Distributions of all segments per conditions normalized to probability density function (PDF). Autocorrelation analysis was performed on the same cells as NND analysis, N and n are indicated above. **(K)** Same as (J) for unstretched neurons (gray) and 100s 30% strain (yellow).

To detect local nanoscale structural changes upon stretching, we developed two complementary analysis methods to quantify variations in βII-spectrin C-terminus distances. The first one, measuring interdistances between consecutive localization clusters along the axonal axis, yielded a distribution centered at ∼180 nm in unstretched conditions (Supplementary Fig. 2), consistent with the reported ∼180-190 nm period (*17–19*). The second one, measuring nearest neighbor distances (NNDs) along the axonal axis, yielded a distribution centered on shorter values (∼170 nm) (Fig. 1B, Supplementary Fig. 2), because NND analysis selects closest rather than consecutive neighbors. NND analysis is more sensitive to local nanoscale distortions and more robust to gaps in the detected lattice arising from βII-spectrin underlabeling or constitutive MPS remodeling (*39*). Thus, NND analysis is presented in the main text and interdistance analysis in supplementary information (Supplementary Fig. 2, 5), although both methods revealed similar stretch-induced changes.

Previous studies have shown that spectrin is required to maintain axonal physical integrity during organism movements (*29*), which trigger acute physiological strains of 5-15% over 1-10 seconds on axons (*30*). Consistent with this mechanoprotective function, studies using optical fiber-induced forces and theoretical models indicate that the MPS acts as a shock absorber through reversible deformation of spectrin tetramers (*24*, *37*). To test this directly, we applied a 30% substrate strain, resulting in an effective ∼19% strain of the MPS, as measured by live microscopy of GFP-βII-spectrin photobleached before stretching (Supplementary Fig. 3). Importantly, STORM imaging of endogenous βII-spectrin C-terminus in axons fixed immediately after a 30% strain applied over 1 s showed that this mechanical stimulus shifted a fraction of NNDs from the main peak to larger NNDs above 200 nm (Fig. 1C). Subtracting control from stretched distributions showed that this population was ∼15% of total NNDs (Fig. 1 C,E). Increased NNDs could arise from unfolding of multiple spectrin repeats within spectrin tetramers or from force-induced ruptures in the MPS. Spectrin repeats refold rapidly after tension release (<1 second) (*34*, *35*), whereas spectrin-actin bonds may require minutes to reform (*22*, *25*, *38*, *39*). Thus, to distinguish between these mechanisms, we applied a 30% substrate strain (1s) followed by relaxation (1s) and immediate fixation (Fig. 1D). Remarkably, this strain-relaxation protocol restored the NND distribution to near-control levels, the excess population above 200 nm disappeared (∼1%), as shown by the subtraction analysis (Fig. 1D,E). This result indicates that MPS elasticity involves reversible unfolding of spectrin tetramers (Fig. 1F). Single-molecule force spectroscopy demonstrates that individual spectrin repeats unfold reversibly, each gaining ∼32 nm in contour length (*34*, *35*). Spectrin tetramers consist of two αβ heterodimers that associate head-to-head along the axonal axis, generating 37 paired positions along the tetramer length. Consequently, unfolding of 1 to 10 separate pairs of repeats out of the 37 along the tetramer length would produce extensions within the range measured in our experiments (Fig. 1C). Nevertheless, only a fraction of tetramers unfold upon stretching (Fig. 1C), indicating non-uniform force distribution across spectrin during axonal deformation.

Single-molecule studies demonstrate that force loading rate controls molecular interactions. Fast rates increase the forces required for protein domain unfolding (*34*, *35*), generating force surges (25-35 pN for βII-spectrin (*34*, *35*)), and also increase the forces required for noncovalent bond dissociation (*46*, *47*). To investigate strain rate effects on the MPS, we applied a 30% substrate strain over 100 seconds, mimicking gradual, local axonal deformations of tens of percent induced by neighboring brain cells such as postsynaptic terminals (*11*, *31*), or microglia (*32*). This slow strain led to NND distributions similar to unstretched controls, and did not generate extended NNDs above 200 nm (∼2%)(Fig. 1E, Supplementary Fig. 4). This suggests that at slow rates, concurrent unfloding and refolding of spectrin repeats during stretching maintain quasi-equilibrium (*35*), preventing net structural changes. Thus, stretching rates during organism growth over several days are unlikely to impact MPS supramolecular organization (*48*).

Interdistance analysis revealed similar relative stretch-induced changes (Supplementary Fig. 5). To assess mechanical effects on MPS periodic organization, we performed autocorrelation analyses to quantify the global coherence of the periodic pattern over 2 µm axonal segments (Fig. 1G). As expected in unstretched axons, the autocorrelation function exhibited a predominant ∼180 nm period (*17–19*) (Fig. 1G,H). The degree of periodicity, reflecting MPS lattice integrity, was measured by the amplitude of the first peak in autocorrelation functions (Fig. 1I). A 30% strain over 1 second maintained the predominant ∼180 nm period (Fig. 1H,J, Supplementary Fig. 6) but reduced autocorrelation amplitudes by ∼4-fold (Fig. 1I). This indicates inhomogeneous spectrin tetramer unfolding across adjacent lattice units, reducing MPS periodicity. In addition, a fraction of the 180 nm main peak in the period distribution shifted to periods above 200 nm (Fig. 1G,J, Supplementary Fig. 6), reflecting segments with more homogeneous spectrin tetramers unfolding. Autocorrelation amplitudes and period distributions remained similar to unstretched controls following 1s-1s 30% strain-relaxation and 100s 30% strain (Fig. 1H-K, Supplementary Fig. 6). Both the period shifts and amplitude changes corroborate the NND and interdistance analyses, demonstrating consistent rate-dependent mechanical responses. Altogether, our findings provide direct molecular evidence that spectrin tetramers in axons undergo reversible unfolding (Fig. 1F). This demonstrates that the MPS operates as a resilient structure in which spectrin unfolding acts as a mechanoprotective molecular shock absorber.

### Fast Traumatic Mechanical Stimuli Induce Irreversible Plastic Deformation of the MPS

Fast and large shear flow or stretching have been used to mimic traumatic brain injury, triggering irreversible axonal degeneration characterized by focal axonal swellings (*2*, *28*, *49*). To investigate MPS response under more traumatic conditions, we applied 30% strain over 0.1 second. STORM imaging of βII-spectrin C-terminus revealed more pronounced effects at this faster strain rate. The main peak of NNDs distribution displayed a ∼10 nm shift to higher values (Fig. 2A,E), while the fraction of extended NNDs (> 200 nm) reached ∼17% of the total (Fig. 2C), similar to 30% strain in 1 s. This ∼10 nm shift may reflect extension of the spectrin supercoil toward its full contour length (∼200 nm) prior to unfolding (*24*). To determine whether these molecular reorganizations involved reversible spectrin tetramer deformations, we applied a 30% strain (0.1s) followed by relaxation (1s) before immediate fixation. Unlike the full recovery observed following the 1s-1s strain-relaxation, the faster 0.1s-1s protocol resulted in incomplete recovery (Fig. 2B). The excess population above 200 nm was eliminated (∼3%, Fig. 2C), indicating reversible spectrin deformation. However, shortened regions below 150 nm appeared (∼6%, Fig. 2B,D), shifting the main NND peak by ∼10 nm to lower values (Fig. 2E). These shortened regions after relaxation likely reflect plastic deformation where tetramers released their pre-existing tension (*25*) following spectrin-actin bond breakage (Fig. 2J).

**Fig. 2.**
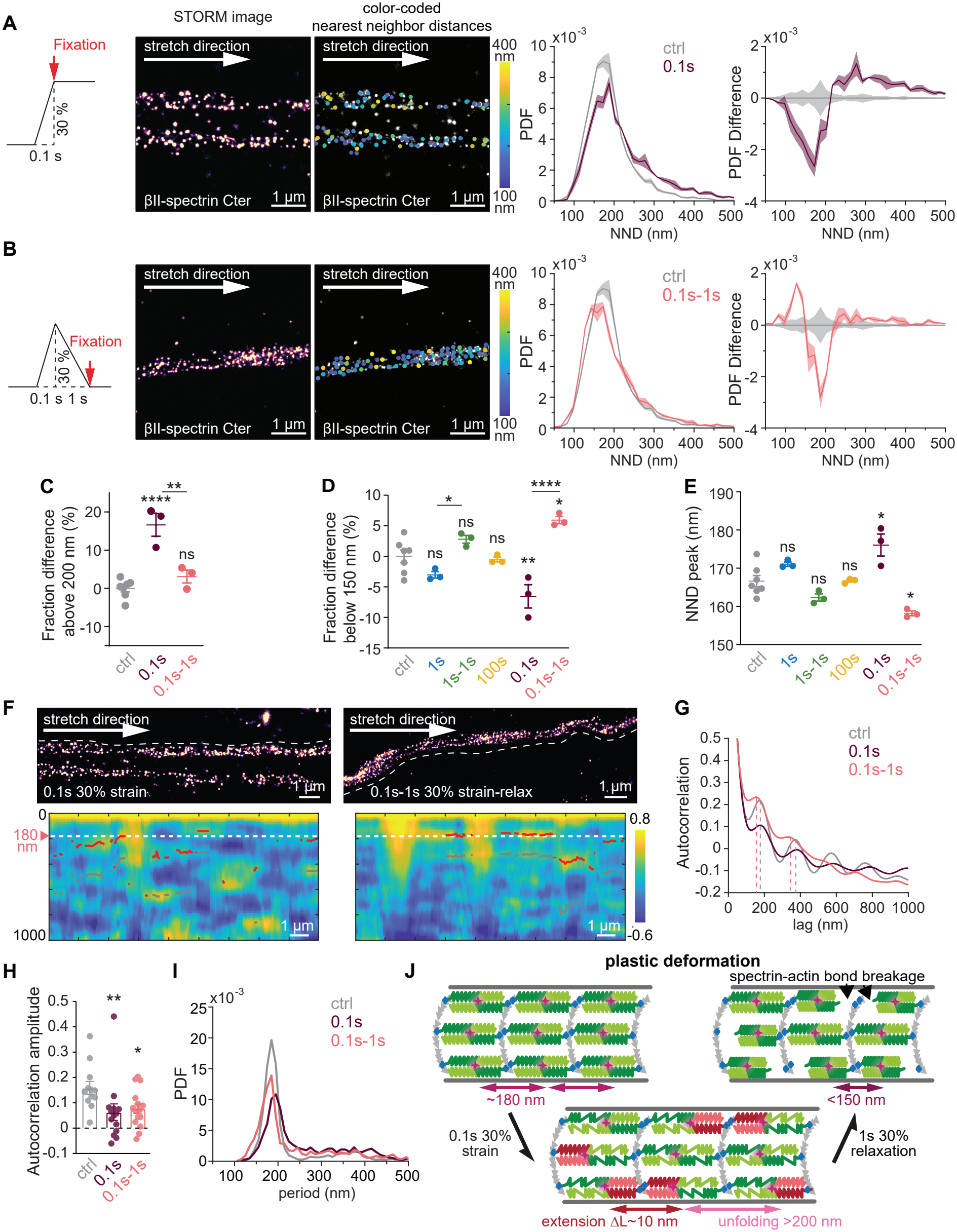
Fast Traumatic Mechanical Stimuli Induce Irreversible Plastic Deformation of axonal MPS. **(A)** STORM image of βII-spectrin in axon fixed immediately after 0.1s 30% strain (left). Colormap of spectrin NNDs (middle left). Distribution of βII-spectrin NNDs for unstretched (gray) and stretched (violet) axons (middle right). Fractional change in spectrin cluster NNDs, expressed as difference between mean of stretched and unstretched axons (right). Stretch direction is horizontal (white arrow). Data: mean ± s.e.m. across independent experiments (N = 3 independent experiments; n = 14 fields of view; 8,281 clusters). **(B)** Same as (A), but for axons fixed after 0.1s 30% strain followed by 1s relaxation (pink). Data: mean ± s.e.m. across independent experiments (N = 3 independent experiments; n = 16 fields of view, 7861 clusters). **(C)** Fraction of spectrin cluster NNDs above 200 nm for unstretched (gray), 0.1s 30% strain (violet), 1s-1s 30% strain-relaxation (pink). Pvalues from one-way ANOVA statistical test: ctrl vs.0.1s Pvalue<0.0001 ****; ctrl vs.0.1s1s Pvalue=0.7339; 0.1s vs. 0.1s1s Pvalue=0.0012 **. Interdistance analysis yielded the same results (Supplementary Fig. 5). **(D)** Fraction of spectrin cluster NNDs below 150 nm for unstretched (gray), 1s 30% strain (blue), 1s-1s 30% strain-relaxation (green), 100s 30% strain (yellow), 0.1s 30% strain (violet), 0.1s-1s 30% strain-relaxation (pink). Pvalues from one-way ANOVA statistical test: ctrl vs. 1s Pvalue=0.3617; ctrl vs.1s-1s Pvalue=0.4399; 1s vs. 1s-1s Pvalue=0.0408 *; ctrl vs. 100s Pvalue=0.9992; ctrl vs.0.1s Pvalue=0.0047 **; ctrl vs. 0.1s-1s Pvalue=0.0107 *; 0.1s vs. 0.1s-1s Pvalue<0.0001 ****. Interdistance analysis yielded the same results (Supplementary Fig. 5). **(E)** NND peak positions determined from geometric means of lognormal fits to NND distributions for each independent experiments for unstretched (gray), 1s 30% strain (blue), 1s-1s 30% strain-relaxation (green), 100s 30% strain (yellow), 0.1s 30% strain (violet), 0.1s-1s 30% strain-relaxation (pink). Pvalues from Mann-Whitney statistical test: ctrl vs. 1s Pvalue=0.1167; ctrl vs.1s-1s Pvalue=0.0667; ctrl vs. 100s Pvalue=0.6667; ctrl vs.0.1s Pvalue=0.0333 *; ctrl vs.0.1s-1s Pvalue=0.0167 *. Interdistance analysis yielded similar results (Supplementary Fig. 5). **(F)** STORM images of βII-spectrin (top) and corresponding sliding autocorrelation analysis (bottom) for 0.1 s 30% strain (left), and 0.1s-1s 30% strain-relaxation (right). Autocorrelation maps: x-axis (axon segments), y-axis (lag distance (nm)), color encodes amplitude. Detected periodic segments (see methods) are highlighted by red lines (first period) and gray lines (second period). The expected 180-nm MPS period (white dashed line). Stretch direction is horizontal (white arrow). **(G)** Averaged autocorrelation curves of βII-spectrin distributions from all axonal sliding segments across all cells for unstretched neurons (gray), 0.1s 30% strain (violet), and 0.1s-1s 30% strain-relaxation (pink). Autocorrelation analysis was performed on the same cells as NND analysis, N and n are indicated above. **(H)** Average autocorrelation amplitudes measured from the averaged autocorrelation curves for each field of view. Autocorrelation analysis was performed on the same cells as NND analysis, N and n are indicated above. Data: mean ± s.e.m. of individual fields of view. Pvalues from Mann-Whitney statistical test: ctrl vs. 0.1s Pvalue=0.0013 **; ctrl vs. 0.1s-1s Pvalue=0.0113 *. **(I)** Distribution of βII-spectrin autocorrelation period for unstretched neurons (gray), 0.1s 30% strain (violet), and 0.1s-1s 30% strain-relaxation (pink). Distributions of all segments per conditions normalized to probability density function (PDF). Autocorrelation analysis was performed on the same cells as NND analysis, N and n are indicated above. **(J)** Schematic showing irreversible plastic deformation of spectrin induced by 0.1s 30% mechanical strain. This faster mechanical stimulus induces both reversible elastic deformation of spectrin tetramers (similar to 1s 30% strain), reversible spectrin tetramer extension (pink in schematic, ∼10 nm shift of the main NND peak to higher values), and irreversible structural changes due to partial spectrin-actin dissociation. The plastic deformation is evidenced by the increased fraction of spectrin cluster NNDs < 150 nm, decreased autocorrelation amplitudes, and ∼10 nm shift of the main NND peak to lower values, which persist after relaxation.

Autocorrelation analyses showed that 30% strain over 0.1 second decreased autocorrelation amplitudes by ∼3-fold (Fig. 2F-H) and shifted a fraction of the ∼180 nm periods to values above 200 nm (Fig. 2I, Supplementary Fig. 6). Unlike 1s strain-relaxation, relaxation after a 0.1s strain did not restore the autocorrelation amplitude, which remained ∼2-fold reduced (Fig. 2G,H), indicating partial loss of MPS periodicity. The predominant period also decreased by ∼10 nm (Fig. 2G), consistent with shortened spectrin tetramers, resulting in a period distribution significantly different from unstretched controls (Fig. 2I). The autocorrelation analysis agreed with NND analysis and interdistance analysis (Supplementary Fig. 5), strengthening evidence for irreversible plastic deformation of the MPS triggered by faster stretch. This strain-rate dependence aligns with single-molecule observations showing that faster loading rates generate stronger force surges during spectrins unfolding (*34*, *35*) that can mechanically dissociate non-covalent bonds (*46*) at spectrin-actin and spectrin-spectrin interfaces. Such bond dissociation would trigger irreversible plastic deformation (Fig. 2J) rather than elastic recovery (Fig. 1F), consistent with mechanical damage during traumatic injuries (*2*, *13*, *28*).

### The MPS is a mechanosensitive structure with reversible force-induced reorganization

Next we tested whether, beyond protein deformation, MPS mechanosensing involves protein reorganization. Force-dependent protein recruitment or dissociation occurs in mechanosensitive structures like integrin adhesions (*5*, *6*) and actin stress fibers (*50*), and could enable MPS adaptation to new mechanical environments. Several actin-binding and regulatory proteins are mechanosensitive (*3*, *51*, *52*). Importantly, adducin, an essential MPS component localized to actin rings, is a loose capping protein, simultaneously binding to the barbed end of an actin filament and β-spectrin Nter, as demonstrated in erythrocytes (*53*). This dual binding may enable adducin to respond to mechanical forces transmitted through spectrin. Thus, we tested whether MPS-associated adducin is mechanosensitive, in the 1s 30% strain condition where spectrin tetramers display reversible elastic unfolding. Dual-color DNA-PAINT super-resolution (*54*) showed that adducin associates with the MPS in DIV6 neurons and displayed the characteristic alternating labelling of βII-spectrin Cterminus and adducin (Fig. 3A) (*17*). Strikingly, 30% strain applied over 1 s triggered dramatic adducin dissociation from the MPS (Fig. 3B), quantified as decreased adducin/βII-spectrin molecular density ratio (Fig. 3D). To determine whether this reflected underlying actin cytoskeleton disruption or reversible adducin unbinding, we examined recovery after relaxation. Following 1s-1s 30% strain-relaxation, adducin density partially recovered after 100s and 300s (Fig. 3C,D; Supplementary Fig. 7), suggesting preservation of the underlying actin network. Direct actin visualization using phalloidin-alexa647 and STORM confirmed this hypothesis. After 1s-1s 30% strain-relaxation, periodic actin structures remained intact both immediately and after 300 seconds (Supplementary Fig. 8). Together, these results reveal a force-dependent and reversible dissociation of adducin from the MPS, demonstrating that the MPS undergoes reorganization in response to mechanical load and functions as a mechanosensitive structure (Fig. 3E). Adducin dissociation from actin rings, via PKC phosphorylation, has been linked to MPS remodeling through calcium signaling pathways (*39*). Thus, adducin mechanical regulation may contribute to axonal structural plasticity, where force-induced dissociation enables adjustments of axonal mechanical stability or diameter to new physical parameters (*33*).

**Fig. 3.**
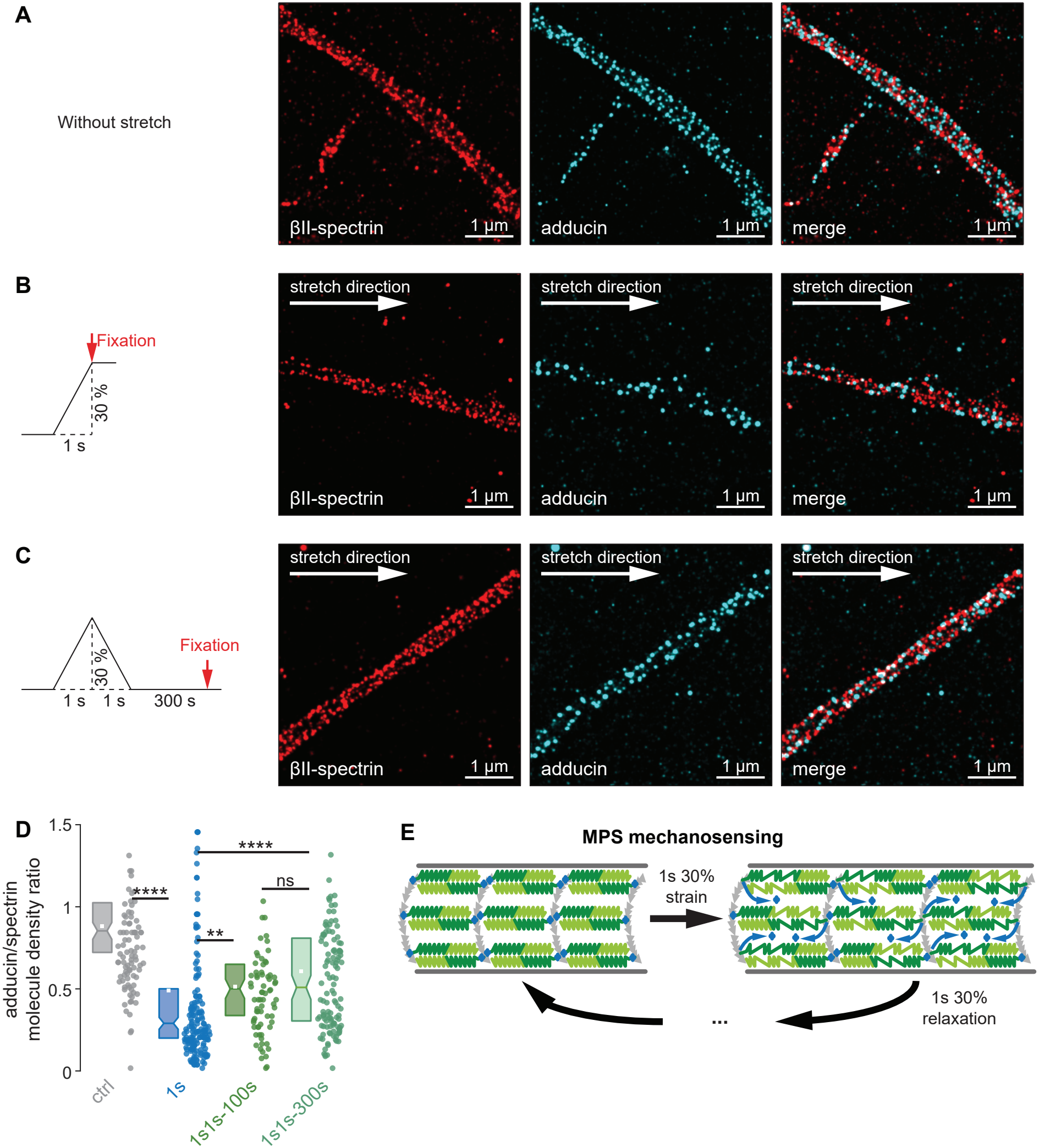
The axonal MPS is a mechanosensitive structure with reversible force-induced reorganization. **(A)** Dual-color super-resolution exchange-PAINT images of βII-spectrin C-terminus (left, red), α-adducin (middle, cyan), and merge (right) in an axon of a DIV6 rat hippocampal neuron under unstretched conditions on the stretching device. **(B)** Same as (A), but for a neuron fixed immediately after a 30% strain applied over 1 s. **(C)** Same as (A), but for a neuron subjected to a 30% strain applied over 1 s followed by 1 s relaxation and fixed 300 s after relaxation. **(D)** Boxplot of α-adducin/βII-spectrin molecular density ratios measured in consecutive non-overlapping 1 µm axonal segments in unstretched axons (gray), immediately after 1s 30% strain (blue, same as (B)), fixed 100 s post-relaxation following 1s-1s 30% strain-relaxation (dark green), and fixed 300 s post-relaxation following 1s-1s 30% strain-relaxation (light green, same as (C)). Data are presented as notch boxes displaying the median (notch) and mean (square) ± percentiles (25–75%). Individual points corresponding to each segment are plotted on the right. Pvalues from Kruskal-Wallis statistical test: ctrl vs. 1s Pvalue<0.0001 ****; 1s stretch vs. 1s1s-100s stretch-relax Pvalue=0.0036 **; 1s stretch vs. 1s1s-300s stretch-relax Pvalue<0.0001 ****; 1s1s-100s stretch-relax vs. 1s1s-300s stretch-relax Pvalue>0.9999. Left to right: N=2 fields of view, n=87 segments, from 2 experiments; N=4 fields of view, n=177 segments, from 2 experiments; N=2 fields of view, n=87 segments from 1 experiments; N=2 fields of view, n=119 segments from 1 experiments. **(E)** Schematic showing that the MPS is a mechanosensitive structure with reversible force-induced reorganization as evidenced by the mechano-dependent dissociation and recovery of α-adducin.

### The MPS is a mechanotransducer and mechanotransduction substrate

The above results demonstrate that the MPS acts as a mechanosensitive structure undergoing protein deformation and reorganization. Since the MPS also templates multiple signaling proteins, including kinases, GPCRs, channels, and proteases (*22*, *40*), it could mediate mechanotransduction by converting mechanical stimuli into biochemical signaling (*1*, *2*). All the previous experiments were performed in Tyrode saline solution to minimize signaling pathway activation and thus isolate direct mechanical effects. Next, we investigated whether mechanical force triggers signal transduction, focusing on the ERK pathway, which mediates ligand-dependent signaling in the axon and requires the MPS (*22*). In saline Tyrode solution, 1s-1s 30% strain-relaxation mechanical stimulation did not change ERK phosphorylation (pERK) levels (Fig. 4A,C). In contrast, in culture medium, the same mechanical stimulation triggered dramatic ∼3-fold pERK increase (Fig. 4A,C), stronger than CB1R agonist or NCAM1 adhesion-mediated signaling (*22*). This force-dependent ERK activation required βII-spectrin, as demonstrated by CRISPR-mediated βII-spectrin depletion (Fig. 4A,C; Supplementary Fig. 9).

**Fig. 4.**
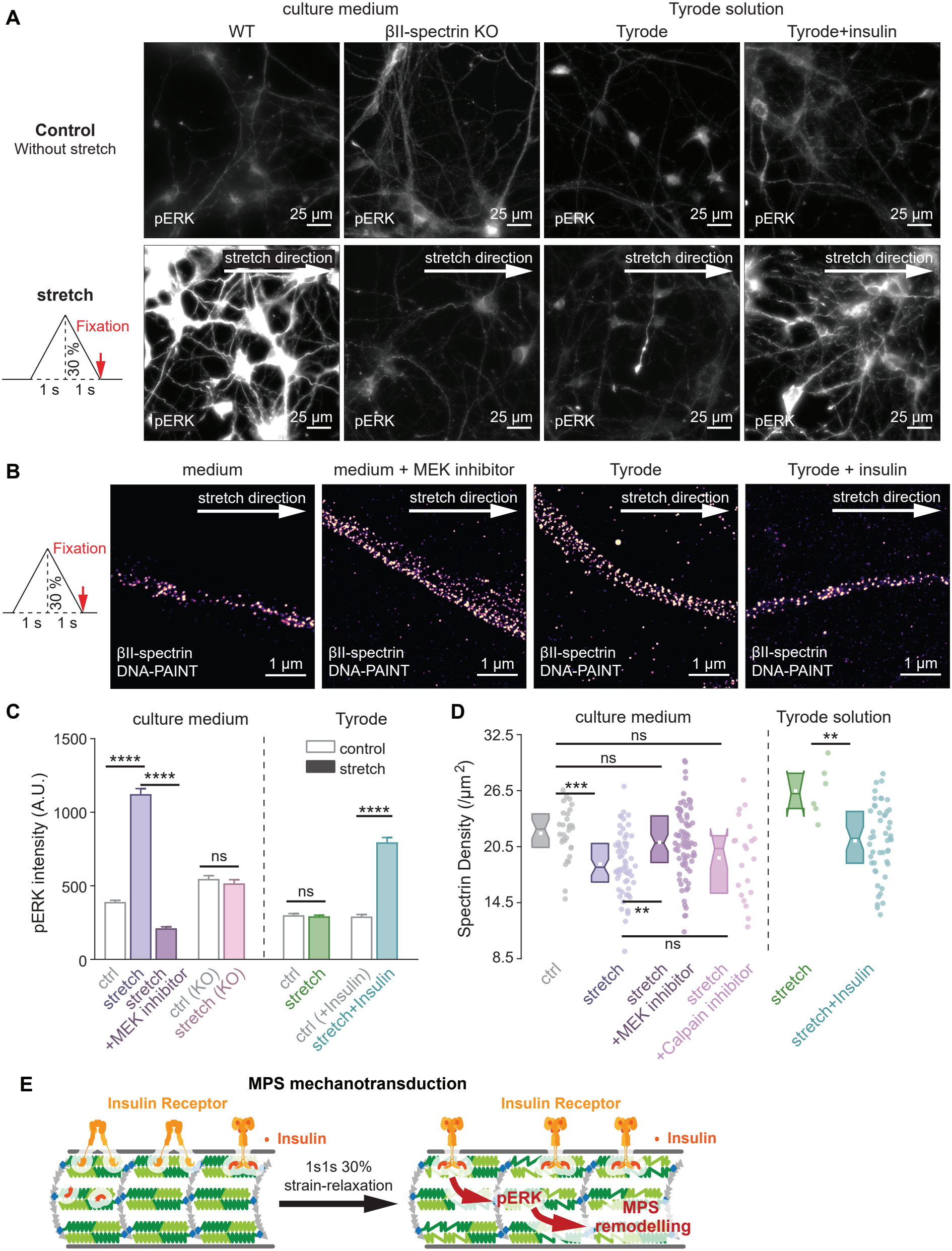
The MPS is a mechanotransducer and mechanotransduction substrate. **(A)** Immunofluorescence images of pERK in DIV6 neurons without stretch (top) and after 1s 30% strain followed by 1s relaxation (bottom) in neurons in culture medium (left), CRISPR-mediated βII-spectrin knockout (KO) neurons in culture medium (middle left), neurons in saline Tyrode’s solution (middle right), and neurons in saline Tyrode’s solution supplemented with insulin (4 µg/ml) (right). Images were acquired with identical imaging parameters, and have the same fluorescence dynamic range. **(B)** Super-resolution DNA-PAINT images of βII-spectrin C-terminus in axons of DIV6 neurons after 1s-1s 30% strain-relaxation in culture medium (left), culture medium with 20 µM U0126 MEK inhibitor (middle left), saline Tyrode’s solution (middle right), and saline Tyrode’s solution supplemented with 4 µg/ml insulin (right). **(C)** Quantification of pERK fluorescence intensity in DIV6 neurons either without stretch (control, white) or after 1s-1s 30% strain-relaxation (stretch, colored), for the indicated conditions. Data are presented as mean ± s.e.m. Pvalues from Mann-Whitney statistical test: ctrl vs. stretched in culture medium Pvalue<0.0001 ****; stretch in culture medium vs. stretched in culture medium with MEK inhibitor Pvalue<0.0001 ****; βII-spectrin KO neuron ctrl vs. stretched in culture medium Pvalue=0.1297; ctrl vs. stretched in Tyrode’s solution Pvalue=0.5956; ctrl vs. stretched in Tyrode’s solution supplemented with insulin Pvalue<0.0001 ****. Left to right: n=156 images from 4 experiments; n=167 images from 3 experiments; n=84 images from 2 experiments; n=88 images from 2 experiments; n=100 images from 2 experiments; n=96 images from 3 experiments; n=202 images from 3 experiments; n=80 images from 3 experiments; n=124 images from 3 experiments. **(D)** Boxplot of βII-spectrin molecular densities measured in axons under: unstretched in culture medium (gray), or after 1s-1s 30% strain-relaxation (stretch, colored), for the indicated conditions. Data are presented as notch boxes displaying the median (notch) and mean (square) ± percentiles (25–75%). Individual points corresponding to average density of segments in each axon are plotted on the right. In culture medium: Pvalues from Kruskal-Wallis statistical test: ctrl without stretch vs. stretched in culture medium Pvalue=0.0001 ***; ctrl without stretch vs. stretched in culture medium with MEK inhibitor Pvalue=0.8127; ctrl without stretch vs. stretched in culture medium with calpain inhibitor Pvalue=0.0533, stretched in culture medium vs. stretched in culture medium with MEK inhibitor Pvalue=0.0015 **; stretched in culture medium vs. stretched in culture medium with calpain inhibitor Pvalue>0.9999. In Tyrode solution: Pvalues from Mann-Whitney statistical test: stretched in Tyrode’s solution vs. stretched in Tyrode’s solution with insulin Pvalue=0.0020 **. Left to right: N=6 fields of view, n=30 axons from 2 experiments; N=16 fields of view, n=60 axons from 3 experiments; N=14 fields of view, n=76 axons from 2 experiments; N=7 fields of view, n=21 axons from 1 experiment; N=2 fields of view, n=6 axons from 1 experiment; N=10 fields of view, n=49 axons from 2 experiments. **(E)** Schematic showing that insulin and mechanical stimuli coordinate to activate the MAPK/ERK pathway, leading to MPS remodeling. Evidence includes mechanical stimulation increases pERK in culture medium, which is abolished in βII-spectrin KO neurons. MEK inhibitor reduces MPS remodeling in culture medium. In saline solution, insulin increases pERK only upon mechanical stimulation, triggering MPS remodeling.

We then explore if mechanotransduction, as ligand induced ERK activation (*22*), lead to molecular reorganization of the MPS. While 1s-1s 30% strain-relaxation in Tyrode induced reversible elastic deformation of spectrin tetramers (Fig. 1), the same stimulus in culture medium, which triggers robust pERK increase, caused strong spectrin tetramer reorganization or degradation (Fig. 4B). DNA-PAINT super-resolution imaging (*54*) revealed a decreased molecular density of βII-spectrin, compared to unstretched conditions (Fig. 4B,D). This molecular remodeling resembled ligand-induced changes observed after several minutes of agonist stimulation (*22*) but occurred within seconds following mechanical stimulation. MEK inhibition by U0126 reduced both mechano-dependent ERK phosphorylation (Fig. 4C; Supplementary Fig. 10) and MPS remodeling (Fig. 4B,D), demonstrating pERK dependence. However, unlike ligand-dependent ERK activation, mechano-dependent MPS remodeling was not reduced by the calpain inhibitor MDL 28170 (Fig. 4D; Supplementary Fig. 10) (*22*, *39*). Our results demonstrate that the MPS is required for mechanotransduction in the axon, and that the resulting signaling pathways lead to MPS remodeling. The MPS is thus both the origin and the substrate of mechanotransduction.

We next asked what drives this robust mechano-dependent ERK activation in culture medium. Mechanotransduction can be triggered by direct regulation of signaling protein activity by mechanical forces, as demonstrated for PIEZO1 channel calcium signaling (*14*), and Src kinase (*41*). However, direct actomyosin-dependent (*55*) or indirect PIEZO1-mediated (*14*) ERK activation alone cannot account for this response, since ERK activation was absent in Tyrode solution. ERK activation downstream of growth factor receptors has been implicated in mechanotransduction (*2*, *56*). Thus, we tested whether MPS-dependent mechanical activation of ERK requires soluble factors in the culture medium. Insulin is the only growth-promoting factor present (*57*) and is essential for neuronal homeostasis and plasticity (*58*). We thus performed experiments in Tyrode supplemented with insulin. Under these conditions, 1s-1s 30% strain-relaxation triggered robust pERK increase (Fig. 4A,C) and spectrin tetramer remodeling in the MPS (Fig. 4B,D). These results demonstrate that insulin and mechanical stimuli coordinate to activate the MAPK/ERK pathway, leading to MPS remodeling (Fig. 4E).

## Discussion

Our results demonstrate that the MPS functions as a genuine mechanosensor and mechanotransducer, such as well-established structures including integrin adhesions (*59*), nuclear lamina (*60*, *61*), or caveolae (*7*, *8*). Spectrin, similar to talin in integrin adhesions and vimentin in intermediate filaments, possesses repeat domains composed of alpha-helix bundles that unfold under force (*5*, *6*, *44*), conferring shock-absorbing properties (*62*) and protection against large cellular deformations (*63*). Using a 30% strain, we provide direct molecular evidence that spectrin tetramers reversibly unfold in living axons through rate-dependent mechanisms. We observed, reversible unfolding at physiological rates (1 s^-1^), MPS plastic deformation through bond dissociation at traumatic rates (10 s^-1^), and adaptive refolding at slow rates (0.01 s^-1^). These distinct mechanical regimes enable the MPS to protect axonal integrity during movement (1 s timescale) (*29*, *30*), adapt to sustained deformations during growth (100 s timescale) (*48*), and undergo controlled failure that may trigger repair under trauma (0.1 s timescale) (*2*, *13*, *28*). Besides mechanoprotection, force-dependent protein unfolding can also regulate the recruitment or release of binding partners, a classical mechanism of mechanosensing. For instance, zyxin reversibly binds tensed filaments (*50*), while talin responds to force by releasing RIAM (*64*) and recruiting vinculin (*5*, *6*). Here, we show that adducin is a mechanosensitive capping protein that reversibly dissociates from the spectrin-actin scaffold under mechanical load. This mechanical dissociation could cooperate with that induced by PKC-dependent adducin phosphorylation (*39*) to promote MPS remodeling. Furthermore, MPS-associated processive actin elongator formin (*39*) exhibits force-dependent regulation of its activity (*43*). Thus, force-dependent axonal structural plasticity could be triggered by the combined release of adducin from actin barbed-ends and formin activation, enabling actin polymerization to regulate ring diameter (*33*) or reinforce axonal mechanical stability.

In addition to mechanosensing, the MPS orchestrates mechanotransduction in axons, which requires both βII-spectrin and insulin, activates the MAPK/ERK pathway and triggers rapid MPS remodeling. MPS-generated forces can be transmitted to associated proteins known to be mechanosensors in non-neuronal cells, including Src kinase (*41*), and Myosin II (*42*), which both lead to downstream ERK activation (*22*, *55*, *56*). Yet ERK mechanical activation depends on insulin, indicating that insulin-sensitive receptors are strong mechanotransducer candidates. Supporting this, in neurons, insulin and insulin-like-growth-factor receptors mediate signaling and lead to basal ERK activation (*65*). Structuraly, insulin receptors undergo large conformational changes during activation (*65*), analogous to force-regulated integrins (*66*), suggesting direct force modulation. Indirect mechanisms could also be involved, including their recruitment to membranes by mechanical force (*67*). The findings that the MPS both triggers and is remodeled by mechanotransduction may have implications for pathologies such as traumatic brain injury, Alzheimer’s disease, and Parkinson’s disease, all characterized by impaired neuronal mechanical integrity (*2*, *12*, *13*). In line with our findings, insulin-based treatments targeting these pathologies are currently under investigation in clinical trials (*68*).

Although approaching traumatic range, 30% strain enabled us to reveal molecular MPS responses. Smaller physiological strains (5%) (*30*) could probably also induce MPS-dependent mechanotransduction in axons as demonstrated in non-neuronal adherent cells (*6*). We propose that MPS-dependent mechanotransduction in axons could serve as an adaptive mechanism in which low-level signaling promotes local structural plasticity, analogous to actin stress fiber remodeling in non-neuronal cells (*50*). Similar mechanisms likely operate in other neuronal compartments with spectrin-actin structures, including the axon initial segments (*23*), but also dendritic spines (*18*), where mechanical forces (*11*) and insulin regulate synaptic plasticity (*58*). Beyond neurons, comparable mechanisms may also occur in erythrocytes (*36*), fibroblasts (*69*) or endothelial cells (*70*), where forces act on membrane-associated spectrin-actin networks. Through mechanosensing and mechanotransduction, these spectrin-actin structures can coordinate local cytoskeletal remodeling with transcriptional programs determining cell shape, function, and fate (*71*).

## Acknowledgments

We are grateful to Pierre Nassoy and Franziska Wetzel for the design and development of the stretching device compatible with super-resolution microscopy, and to Pierre Nassoy for his insightful and extensive discussions on the mechanobiological responses of proteins in cells. We thank Christophe Leterrier for insightful discussions, help with actin imaging and feedback on the manuscript; Marie-Lise Jobin for her help with STORM imaging; Amine Mehidi for his help with photobleaching experiment; Ani Jose for the development of custom microscope used for DNA-PAINT imaging; Rémi Sterling and Rémi Galland for the help of 3D-miling and microfabrication; Marion Bouyer for performing preliminary experiments. We thank the IINS Cell Biology Facility used in this study, supported by the GPR BRAIN_2030; the Bordeaux Imaging Center a service unit of the CNRS-INSERM and Bordeaux University, member of the national infrastructure France BioImaging supported by the French National Research Agency (ANR-24-INBS-0005 FBI BIOGEN), in particular Magali Mondin for her advices on STORM experiments.

## Author contributions

A.B., B.L. and G.G. conceptualized the project and designed the experiments. X.Z., F.N.V., A.B. and G.G designed the adaptation of the stretching device to neuronal long-term culture. X.Z. performed and analysed the experiments combining cell stretching and STORM or DNA-PAINT. T.D., X.Z. performed and analysed the experiments on mechanotransduction. X.Z, T.D. performed and analysed bleaching experiments. S.D. designed the strategy and plasmids for GFP-βII-spectrin expression and CRISPR-Cas9-mediated βII-Spectrin inactivation. X.Z. performed DNA-PAINT with the help of M.C. X.Z., J.B.T. and B.L. developed super-resolution image analyses routines. X.Z. generated the figures. A.B., B.L., X.Z. and G.G. wrote the manuscript. All authors discussed the results and commented on the manuscript. A.B., D.C., B.L. and G.G. secured funding acquisition.

