## Supplementary Material for "The neuronal membrane periodic skeleton is mechanosensitive and triggers mechanotransduction"

*Corresponding author. Email: anna.brachet@u-bordeaux.fr, brahim.lounis@u-bordeaux.fr and gregory.giannnone@u-bordeaux.fr


**The PDF file includes:**

Materials and Methods
Supplemetary Figure 1 to 10

### Materials and Methods

#### Hippocampal neurons culture

Dissociated hippocampal neurons from E18 Sprague-Dawley rat embryos of either sex were prepared. All the animals were used according to the guidelines established by the European Animal Care and Use Committee (86/609/CEE) and was approved by the local ethics committee. Hippocampi from E18 rat pups were dissected and homogenized by trypsin treatment followed by mechanical trituration. Neurons were seeded either on the home-made stretching device at a density of 100000 cells per device or on spin-coated polydimethylsiloxane (PDMS)-coverslip for culture optimization experiments (Supplementary Figure 1). Cultures were maintained at 36.5°C, 5% CO2 in Neurobasal medium (NB, Thermofisher Scientific, cat # 21103049) supplemented with 2 mM L-glutamine and B27 plus (Thermofisher Scientific, cat # A3582801) neuronal supplement and 1.5% horse serum, during 2-3 days in vitro (DIV). Medium was then replaced by serum-free Neurobasal medium supplemented with B27 to inhibit further glial cell proliferation. Stretching experiments were performed at DIV6.

#### Antibodies and drugs

The following primary antibodies were used: mouse monoclonal antibody against βII-spectrin Cter (BD Biosciences, 612563, 1:500), rabbit polyclonal antibody against βIV-spectrin Cter (Thermo Fisher Scientific, PA5-62972, 1:500), chicken monoclonal antibody against MAP2 (Synaptic Systems, 188006, 1:4000), rabbit polyclonal antibody against α-adducin (abcam, ab51130, 1:200), mouse monoclonal antibody against Ankyrin-G (NeuroMab, N106/36, 1:50), rabbit monoclonal antibody against Phospho-p44/42 MAPK (Erk1/2) (Cell Signaling, 4370S, 1:500). The following secondary antibodies were used at 1:500: anti-mouse Alexa647-conjugated antibody (Thermo Fischer Scientific, A21235), goat anti-rabbit Alexa488-conjugated antibody (Thermo Fischer Scientific, A11008), goat anti-rabbit Alexa647-conjugated antibody (Thermo Fischer Scientific, A21244), goat anti-chicken Alexa405-conjugated antibody (Thermo Fischer Scientific, A11008), goat anti-chicken Alexa488-conjugated antibody (Thermo Fischer Scientific, A11039); for DNA-PAINT: Anti-Mouse IgG kappa light chain (Clone: 1A23) conjugated with docking site 1 (Massive Photonics, MASSIVE-sdAB 2-PLEX), Anti-Rabbit IgG (Clone: 10E10) conjugated with docking site 2 (Massive Photonics, MASSIVE-sdAB 2-PLEX).

The following drugs were used: Alexa Fluor™ Plus 647 Phalloidin (Thermo Fischer Scientific, A30107, 1:400), insulin (4 µg/ml, Sigma-Aldrich, 11070-73-8), MEK inhibitor U0126 (20 µM; Cell Signaling, 9903S), calpain inhibitor MDL 28170 (10 µM; Santa Cruz Biotechnology, sc-201301).

#### Lentivirus production and transduction of hippocampal neurons

For eGFP- βII-spectrin expression: eGFP- βII-spectrin sequence (pCDNA3-CMV-eGFP- βII-Spectrin, a gift from Van Bennett (Duke University, USA)) was subcloned in the lentiviral plasmid hSyn_eGFP (a gift from Christophe Mulle, Bordeaux University, France). For CRISPR-Cas9-mediated gene inactivation, the choice of guide RNAs (gRNAs) was done using the web tools (http://crispr.mit.edu) and Chochop (https://chopchop.cbu.uib.no/). The control non-targeting guide RNA (gRNA-CTL) is a gift from CRISPR’EDIT (University of Bordeaux), obtained from a Gecko library screen.

| Construct name | Gene (R. norvegicus) | Oligo sequence |
| --- | --- | --- |
| CRISPR-Cas9 control | | 5' CACCGATATTTCGGCAGTTGCAGCA 3' |
| | | 5' AAACTGCTGCAACTGCCGAAATATC 3' |
| CRISPR-Cas9 SPTBN1 | Sptbn1: ID 305614 | 5' CACCGTCTGGTTACAGATATCAGCG 3' |
| | | 5'AAACCGCTGATATCTGTAACCAGAC 3' |

To construct gRNA expression vectors, a pair of complementary 20 bp oligos for each gRNA sequences was annealed and first cloned into all in one vector pSpCas9(BB)-2A-GFP (PX458) (Addgene plasmid # 48138; http://n2t.net/addgene:48138; RRID: Addgene_48138). The lentiviral plasmids were then generated in two steps: first the cassette U6-gRNA was extract (XhoI/PstI) and ligate in the lentiviral plasmid hSyn_eGFP. eGFP was then replaced by SpCas9-2A-eGFP (digestion AgeI/BsrGI). All the constructs were confirmed by sequencing. Lentivirus were all produced at the vectorology plateform Vect’UB (TBM-Core CNRS UAR3427 INSERM US005 Université de Bordeaux, 33000 Bordeaux, France). The lentiviruses were added to hippocampal neuronal cultures at DIV2 at a multiplicity of infection (MOI) of 5 for photobleaching experiment and βII-spectrin knockout. The infectious inoculum was removed 24 hours later, and replaced by serum-free Neurobasal medium supplemented with B27.

#### Micromechanical stretching device compatible with super-resolution microscopy

The stretching device compatible with super-resolution microscopy and single protein tracking was described previously (*1, 2*). Briefly, prior to assembly, an ultra-thin polydimethylsiloxane (PDMS) sheet (10 µm; Sylgard 184, DE9330, Samaro) was reinforced by a thicker elastomer frame (40 µm, PF film X0; 1.5 mil; Gel-Pak). The 40 µm elastomer frame was pre-cut to the size of the glass coverslip with a squared (3 mm × 3 mm) observation window using a Graphtec cutting plotter (Graphtec Craft ROBO pro; CE5000-40-CRP). The reinforced PDMS substrate was first plasma-cleaned on the top surface and pre-coated with poly-L-lysine (1mg/ml; Sigma-Aldrich, P2636) on the observation 3x3 mm window for 60 min at room temperature (RT), washed with sterile water, then the back of the PDMS sheet was plasma-cleaned and deposited on a plasma-cleaned glass coverslip, lubricated by a thin layer of low-viscosity glycerol (Merck, 1040950250 and Sigma-Aldrich, G5516). The uniaxial stretch was applied using a 3D-milled (Charlyrobot, Mecanumic) Polymethyl Methacrylate (PMMA) (Evonik, Germany) device consisting of a fixed holding arm and a mobile arm, positioned on opposite sides of the observation chamber on the elastomer frame. The mobile arm was connected to a mechanical motor (U-521 PILine® Linear Stage; 18 mm; Linear Encoder; 0.3 µm resolution; PI). The full device was assembled using liquid PDMS (Sylgard 184, DE9330, Samaro) to glue the PDMS/glycerol-coated glass coverslip to the stretching and holding arms. To reduce toxicity and contamination, prior to assembly, the PMMA chamber and stretching arm were sterilized with Peralex9 Hecto (Franklab, Ref. 1047420) for 20 minutes, followed by washes with MilliQ water. The device was then coated with a thin PDMS inner layer on the surface in contact with the culture medium. Fully assembled stretching devices were coated with laminin (Sigma-Aldrich, L2020, 2.5% in laminin buffer) overnight at RT and rinsed with sterile water again before seeding of neurons.

#### Stretching procedure

At DIV6, micromechanical stretching device was mounted on an inverted motorized microscope (Nikon Ti) maintained at 37°C, and the mobile (stretching) arm was connected to a piezoelectric motor (U-521 PILine® Linear Stage; 18 mm; Linear Encoder; 0.3 µm resolution; PI). To calibrate the strain on each stretching device, 0.1 µm fluorescent beads (TetraSpeck Microspheres; Thermo Fisher Scientific; T7279) were adsorbed on the stretching chamber. A small arm displacement (corresponding approximatively to 2-3% strain) was used to calculate the arm displacement required to reach 30% strain based on the distances between pairs of

PDMS-adsorbed beads before and after stretch: $Strain=(L_{stretch}-L_0)/L_0$, where $L_0$ is the beads distance before stretch and $L_{stretch}$ is the distance for same beads after stretch. Cells were exposed to strains of 30% in 0.1 s, 1 s and 100 s, with or without relaxation, followed by rapid cell fixation. For experiments in which cells were fixed immediately after stretching without relaxation, a plastic bar was glued in front of the stretching arm to maintain the stretched position during all subsequent steps.

#### Photobleaching experiment

Photobleaching experiments were performed at 37°C with an inverted motorized microscope (Nikon Ti) equipped with a CFI Apo TIRF ×100 oil, NA 1.49 objective, and a FRAP module (iLas2, Gataca Systems). Neurons were infected with GFP-βII-spectrin at DIV2 and imaged at DIV6. A GFP image was first acquired. Photobleaching was performed on selected regions of interest (ROIs) using the FRAP module and the 488-nm laser (50% power, 100 mW). Following bleaching, a second GFP image was acquired, followed by a 30% mechanical strain applied over 0.1 s and the acquisition of a last GFP image. βII-spectrin incorporated into the MPS is highly stable, with negligible fluorescence recovery over 30 min, as previously reported (*3*). Therefore, during the time scale of the experiment, fluorescence recovery of GFP-βII-spectrin was considered negligible. The effective MPS strain was quantified by comparing the length of the bleached regions of interest before and after stretching.

#### Immunostaining

For immunostaining used in conventional fluorescence microscopy and single-color STORM imaging, neurons were fixed with 4% paraformaldehyde (PFA) in PBS containing 4% sucrose for 10 min, washed four times with PBS, and quenched with 50 mM ammonium chloride ($NH_4Cl$) for 5 min, followed by three PBS washes. Neurons were then permeabilized and blocked with 0.1% Triton-X-100 in PBS supplemented with 1% BSA and 0.5% fish gelatin for 60 min at RT. Neurons were incubated with primary antibodies in blocking buffer overnight at 4°C, washed three times with PBS, and then stained with secondary antibodies in blocking buffer for 45 min at RT, followed by a second fixation with 2% PFA for 10 min, and washed three times with PBS. Samples were stored in PBS before imaging.

For single-color STORM imaging of βII-spectrin, neurons were immunostained for βII-spectrin, along with MAP2 as a dendritic marker and/or βIV-spectrin to localize the axon initial segment. Only βII-spectrin was imaged using STORM with secondary antibodies conjugated with Alexa-647, whereas MAP2 and βIV-spectrin were imaged using conventional fluorescence microscopy.

For single-color STORM of actin, neurons were incubated with 0.25% Triton, 0.1% glutaraldehyde in PEM (PEM = 80 mM PIPES, 5 mM EGTA, 2 mM MgCl2, pH 6.8) for 30 s at 37 °C, then fixed with 0.25% Triton, 0.5% glutaraldehyde in PEM and incubate for 10 min at 37°C. After, neurons were quenched with 0.1% NaBH4 in PBS for 7 min at RT, rinsed two times quickly with PBS, and then permeabilized and blocked with 0.1% Triton X-100, 0.22% fish gelatin in PBS for 60 min. Neurons were incubated with MAP2 antibody for 3 hours at RT, wash three times with PBS and stained with secondary antibody conjugated with alexa 488 RT 1 h, wash three times with PBS. Afterwards neurons were stained with 500 nM Alexa Fluor™ Plus 647 Phalloidin in PBS overnight at 4°C. Samples were stored in PBS supplemented with 500 nM phalloidin before imaging.

For single-color and two-color DNA-PAINT, neurons were fixed with 4% PFA in PBS containing 4% sucrose for 10 min, washed four times with PBS. Neurons were then quenched with 50 mM $NH_4Cl$ for 5 min, washed three times with PBS, and permeabilized and blocked with 0.2% Triton-X-100 in PBS supplemented with 3% BSA for 90 min at RT. Neurons were incubated with primary antibodies (chicken monoclonal antibody against MAP2, mouse monoclonal antibody against βII-spectrin Cter and/or rabbit polyclonal antibody against α-adducin) in incubation buffer (Massive Photonics) overnight at 4°C, washed three times with PBS, and then stained with secondary antibodies conjugated with docking sites (Massive Photonics) in incubation buffer (Massive Photonics) for 45 min at RT, followed by a second fixation with 4% PFA for 10 min, washed three times with PBS. Samples were stored in PBS before imaging.

#### STORM and DNA-PAINT super-resolution imaging

STORM and DNA-PAINT super-resolution acquisitions after live stretching and fixation were performed at 25°C on stretching devices using inverted motorized microscopes (Nikon Ti) with similar optical configurations. Both systems were equipped with a CFI Apochromat TIRF 100× oil-immersion objective (NA 1.49), a perfect focus system (PFS-2), and a total internal reflection fluorescence microscopy (TIRF) module (iLas2, Gataca Systems), enabling long-term imaging in oblique illumination mode, which extends the excitation depth beyond strict TIRF to image axons whose diameter exceeds its shallow penetration depth.

Prior to super-resolution imaging, low-resolution epifluorescence images of MAP2, βIV-spectrin, and/or βII-spectrin were acquired to identify axons. For dSTORM imaging (*4*), 0.1 µm fluorescent beads (TetraSpeck Microspheres, Thermo Fisher Scientific) were adsorbed onto the stretching device and imaged throughout the entire acquisition for drift correction. Imaging was performed in a reducing and oxygen-scavenging buffer containing water, glucose, glycerol, aliphatic thiols, and glucose oxidase. Alexa Fluor 647 molecules were initially converted into a dark state using continuous illumination with a 640-nm laser at maximum power (1000 mW). Once a suitable density of single emitters was reached, the laser power was reduced to 50%. Fluorescence was collected by the combination of a dichroic filter and emission filters (dichroic, Di03-R405/488/532/635; emission, FF01-697/58-25; Semrock) and a sensitive scientific complementary metal-oxide semiconductor (ORCA-Fusion, Hamamatsu). Image acquisition was controlled using MetaMorph software (Molecular Devices) in streaming mode at 50 Hz for 40,000 frames. The density of emitting fluorophores per frame was controlled by low-intensity illumination with a 405-nm laser (Omicron, Germany). For STORM imaging of actin filaments, phalloidin was added to the imaging buffer at a dilution of 1:40,000 during acquisition.

For DNA-PAINT imaging (*5*), acquisitions were performed on a similarly configured Nikon Ti microscope. For image registration, 90-nm gold nanoparticles (Cytodiagnostics, G-90-100) were adsorbed onto the stretching chamber and imaged throughout the acquisition. For single-color DNA-PAINT imaging, imager strand #1 (Massive Photonics) was used. For two-color experiments, imager strands #1 and #3 (Massive Photonics) were applied sequentially. Cy3B-labeled DNA imager strands were added to the stretching chamber at concentrations ranging 0.2 to 1 nM and excited with a 561-nm laser (Coherent Obis FP series) at 20 mW at the sample plane. Fluorescence was collected by the combination of a dichroic filter and emission filters (dichroic, Di01-R561; emission, FF01-617/73; Semrock) and a sensitive scientific complementary metal-oxide semiconductor (ORCA-Flash4.0, Hammamatsu). Image acquisition was controlled using MetaMorph software at 10 Hz for 40,000–60,000 frames. For multiplexed Exchange-PAINT imaging (*5*), samples were washed 10 times with PBS between acquisitions to remove the previous imager strand before adding the next one.

#### Image reconstruction

STORM and DNA-PAINT super-resolution images were reconstructed using the Picasso software available on GitHub as previously described (*5*). Drift correction were performed stepwise starting with the fiducial markers for global drift correction, followed by image sub-stack cross-correlation analysis. For 2 colors imaging using Exchange-PAINT, we superimposed the 2 super-resolved images using the gold nanoparticles via the Picasso software.

#### Nearest-neighbor distances (NND) and interdistances analysis

Single-molecule localization microscopy (SMLM) images were reconstructed and analyzed using the SMLM clusterer function in the Picasso software (*5*). To quantify protein organization along the axon longitudinal axis, the nearest-neighbor distance (NND) of each segmented localization cluster was defined as the distance to its nearest neighbor aligned with the axonal axis and calculated using a custom MATLAB program (Supplementary Fig. 2). Briefly, a reference line was manually drawn along the axon direction. For each detected cluster, vectors were computed between its center and the centers of all other clusters, and the angles between these vectors and the reference line were evaluated. Only distances with an angle smaller than a defined threshold ($\leq 30°$) were retained for analysis, ensuring that NNDs reflected protein organization along the axon axis while excluding off-axis connections.

Distances larger than 600 nm were excluded. Distributions were normalized using a probability density function (PDF) and fitted with a lognormal distribution. For stretch experiments, only axons oriented within 45° of the stretch directions were included in the analysis. For probability fraction difference plots, the PDF of the unstretched control condition was used as the baseline. Differences were calculated by subtracting the control unstretched PDF from the PDF of the corresponding stretched condition.

Interdistances were derived from the NND analysis by incorporating directionality. For each cluster, only the nearest neighbor located in the forward direction along the axon was considered, under the same angular constraint (Supplementary Fig. 2). Interdistance distributions and probability fraction differences were analyzed and plotted using the same procedures as for NNDs.

NND were chosen over interdistances in the main figures as these measurements are more robust to variation due to βII-spectrin underlabeling or gaps in the MPS lattice that could be due to its constitutive remodeling (*6*). For interdistance analysis, see Supplementary Fig. 2. Note that interdistances distribution main peak is centered at ~180 nm consistent with the reported MPS period (*4*), whereas the NND distribution main peak is centered at ~170 nm, due to NND's bias toward capturing minimal rather than consecutive spacings. NNDs peak positions (Fig. 2E) and interdistances peak positions (Supplementary Fig. 5F) yielded similar results, but with distinct methodological biases. The 10 nm shift to higher values after 1s 30% strain was significant only with interdistance analysis, whereas the 10 nm shift to lower values after 0.1s-1s 30% strain-relaxation was significant only with NND analysis, reflecting NND's bias toward shorter distances versus interdistance diluting information by averaging effects going towards shorter and larger distances.

#### Autocorrelation analysis

We developed a custom MATLAB program based on autocorrelation analysis of fluorescence intensity profiles along axons. Super-resolution STORM images with a pixel size of 13 nm were used, and the same axonal ROIs as those selected for the NND and interdistance analyses were analyzed to enable direct comparison between methods. For each ROI, fluorescence intensity profiles were extracted along continuous axonal segments by integrating the signal across the full axonal width.

A sliding window of 2 μm was applied along the length of each axon, with a step size of 5 pixels (65 nm), until the entire ROI was covered. Autocorrelation analysis was performed independently for each window to assess local periodicity along the axon. In the resulting autocorrelation maps, the x-axis corresponds to the center position of each window along the axon, the y-axis represents the lag distance, and the color scale encodes the autocorrelation amplitude.

To quantify the integrity of the axonal MPS lattice under each condition, the overall autocorrelation curves (Fig. 1H, 2G) were computed by averaging the autocorrelations of all window segments, and the amplitude (Fig. 1I, 2H) was defined as the difference between the first peak (at ± 182 nm) and the mean of the two first valleys (at ± 91 nm and ± 273 nm, respectively) of the average autocorrelation function calculated for individual images.

To detected periodic segments, we applied the MATLAB findpeaks function on the autocorrelation curves of all window segments. A segment was classified as periodic only if at least 2 peaks were detected and the position of the second peak was approximately twice that of the first ($|\text{2nd peak} - 2 \times \text{1st peak}| < 50$ nm). The position of the first peak was taken as the local MPS period.

#### Fluorescence imaging for quantitative measurement of ERK phosphorylation

For the quantitative measurement of ERK phosphorylation, cultured rat hippocampal neurons (DIV6) were either subjected to a mechanical stimulus (1s-1s 30% strain-relaxation) or left unstretched. Experiments were performed in standard culture medium, Tyrode saline solution, or Tyrode saline solution supplemented with 4 μg/ml insulin. Where applicable, cells were pretreated for 10 min with either the MEK inhibitor U0126 (20 μM) or the calpain inhibitor MDL28170 (10 μM) prior to stretch stimulation, and were maintained in the same drug-containing medium during stretching. An equivalent volume of DMSO was added to the culture medium in control experiments for these drug treatments. Following treatment, neurons were fixed and processed for immunofluorescence staining of phosphorylated ERK (pERK) and βII-spectrin for subsequent DNA-PAINT imaging.

To assess whether stretch induced ERK phosphorylation is spectrin dependent, βII-spectrin was knocked-out using the lentivirus described above. Neurons were infected with the lentivirus at DIV2 and fixed at DIV6. Infected neurons were identified by GFP expression from the viral construct. Knocked-out efficiency was validated by immunostaining against βII-spectrin, and was quantified by the fluorescence intensity of axons (Supplementary Fig. 9).

Samples were first imaged on the same inverted microscope used for STORM imaging, equipped with a 40× oil objective (NA 1.3; Nikon), and illuminated by a Lumencor SOLA light engine (model SOLA 6-LCR-SA). Following conventional fluorescence imaging, samples were transferred to the microscope for super-resolution DNA-PAINT imaging to resolve βII-spectrin reorganization.

The average pERK fluorescence intensity was measured from global field intensity (374.40 μm × 374.40 μm per region) using Fiji imaging software.

#### Spectrin density analysis

Spectrin density was calculated based on segmented DNA-PAINT clusters. Each axon was divided into discrete 1 μm segments, and the cluster density for each segment was defined as the number of clusters divided by the segment area. The overall density for each axon was then derived by averaging the density values across all its segments.

### Supplementary figures

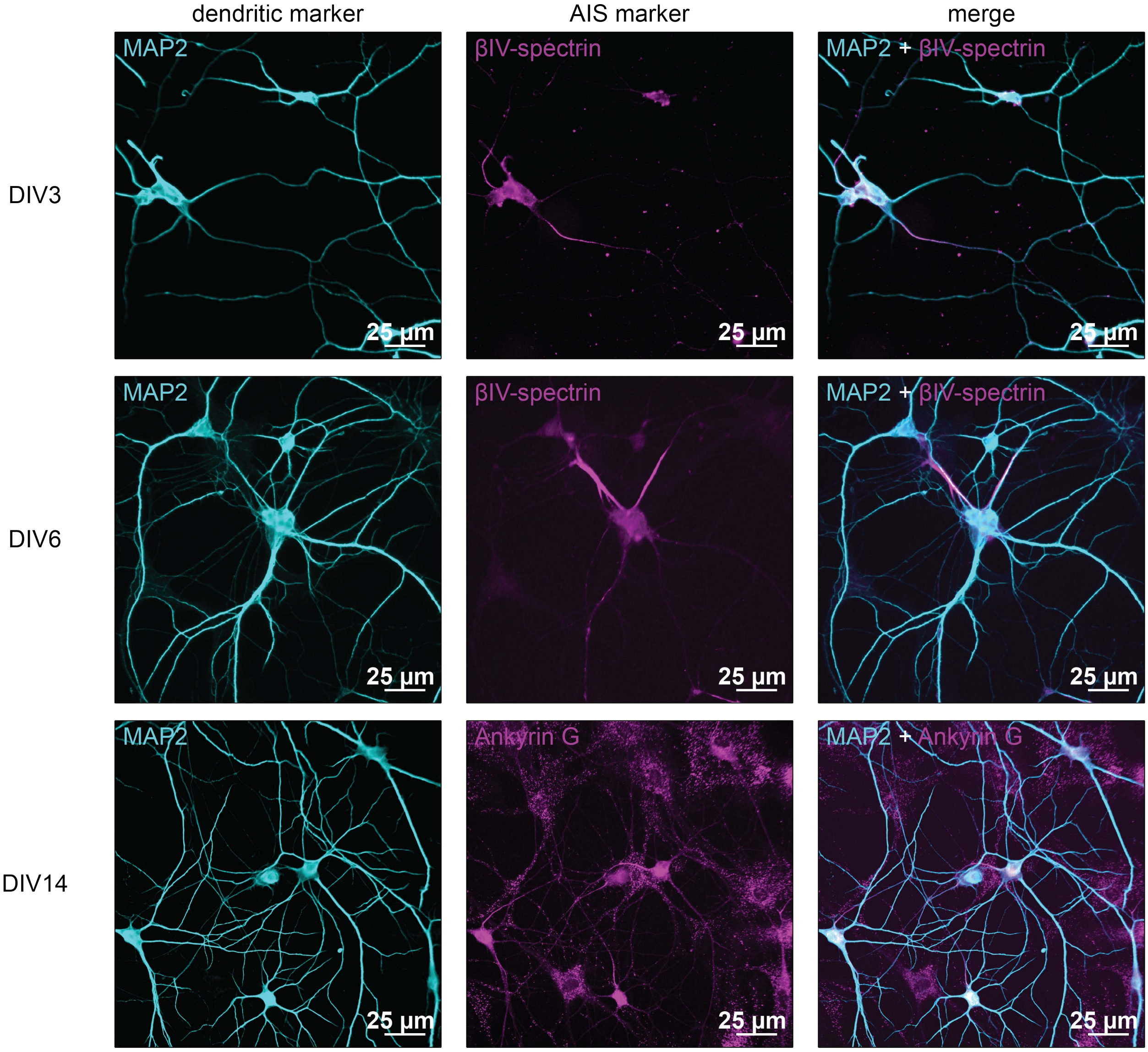


**Supplementary Fig. 1. Neurons grow healthily on PDMS substrates.**

Immunofluorescence images of neurons cultured on a layer of 10 µm PDMS spin-coated on glass coverslips. The substrate was treated following the same steps as for PDMS in the stretching device. Neurons were fixed and labeled with the dendritic marker MAP2 (cyan) and βIV-spectrin or Ankyrin G (magenta) for axon initial segments at different days in vitro (top: DIV3, middle: DIV6, bottom: DIV14).

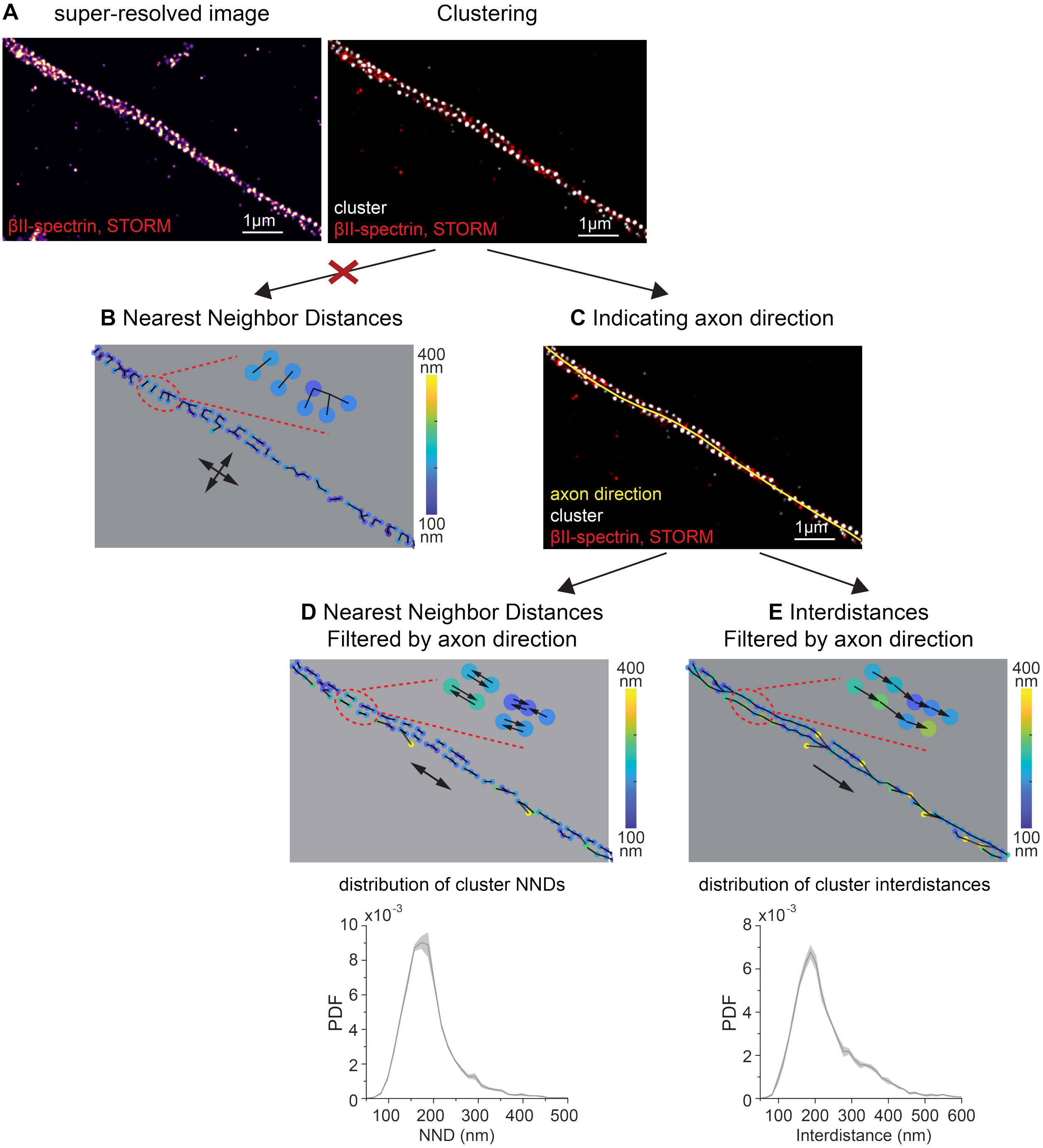


**Supplementary Fig. 2. Workflow for nearest-neighbor distances (NNDs) and interdistances analyses of βII-spectrin in axons.**

**(A)** The Picasso software was used on raw STORM images (left) of βII-spectrin localizations in DIV6 neurons cultured on the stretching device, to select clusters corresponding to genuine localization clusters (right, white objects). **(B)** In the absence of any directional constraints, Nearest-Neighbor Distances (NNDs) include distances between clusters (black lines) across the axonal diameter and along the axonal direction. **(C)** To constrain the analysis to the axon longitudinal axis, a reference line was manually drawn along the axon (yellow line). **(D)** NNDs were calculated only for cluster pairs aligned with the axon axis within a 30° angle (see methods), thereby excluding off-axis connections and isolating distances that reflect the periodic organization of the MPS. The color-coded map (top) displays the filtered NNDs along the axon, with each color corresponding to the NND of an individual cluster. Distribution of the resulting NNDs normalized to probability density function (PDF) Data are presented as mean ± s.e.m. across independent experiments (bottom). **(E)** Colormap resulting from interdistance analysis (top) that further incorporates directionality by considering, for each cluster, only the nearest neighbor located in the forward direction along the axon under the same angular constraint. Distribution of the resulting interdistances normalized to probability density function (PDF) Data are presented as mean ± s.e.m. across independent experiments (bottom).

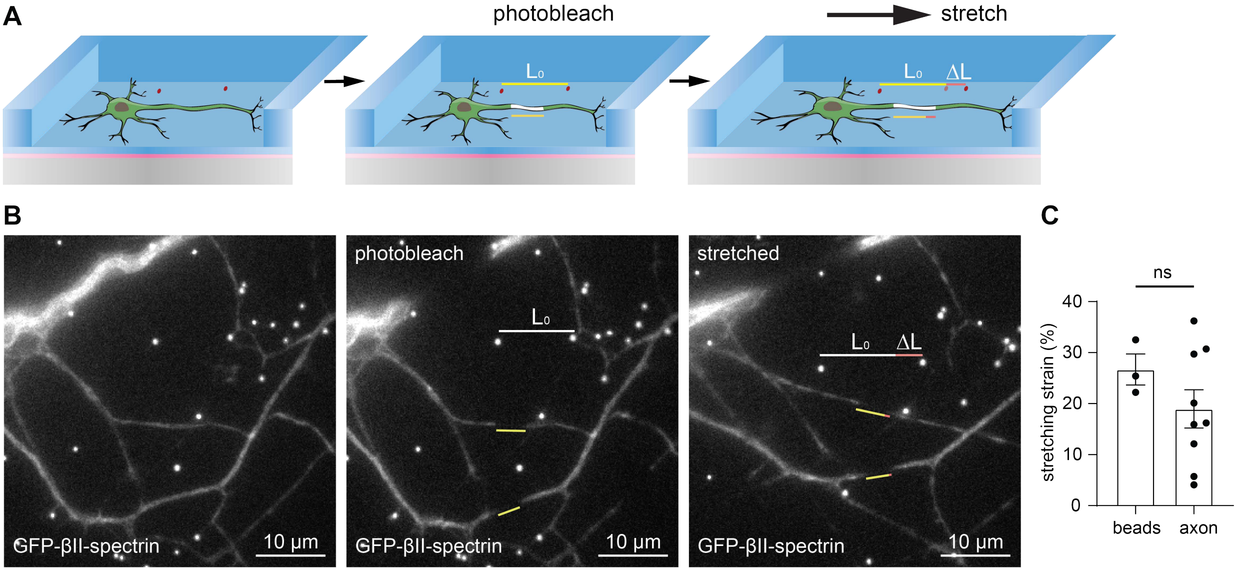



**Supplementary Fig. 3. Photobleaching experiment.**

**(A)** Schematic of the experimental strategy used to calculate the effective MPS strains after we applied 30% substrate strain. A βII-spectrin image was acquired before stretching, followed by photobleaching of selected axonal regions. After image acquisition, a 0.1 s 30% strain was immediately applied, and the same regions were imaged again. **(B)** Representative images of the same axons before photobleaching (left), and after photobleaching before (middle) and after stretching (right). Photobleached regions are indicated by yellow lines, and relative displacements are shown as purple lines. **(C)** Quantification of strains on substrates and axonal strains, calculated respectively using bead displacement and length changes of the photobleached regions. The resulting deformation along the axon is spatially inhomogeneous but does not differ significantly from the deformation of the underlying substrate. actual P value = 0.2818 (Mann-Whitney test). Beads: N=3 experiments; axon: n=9 ROIs from 2 experiments.

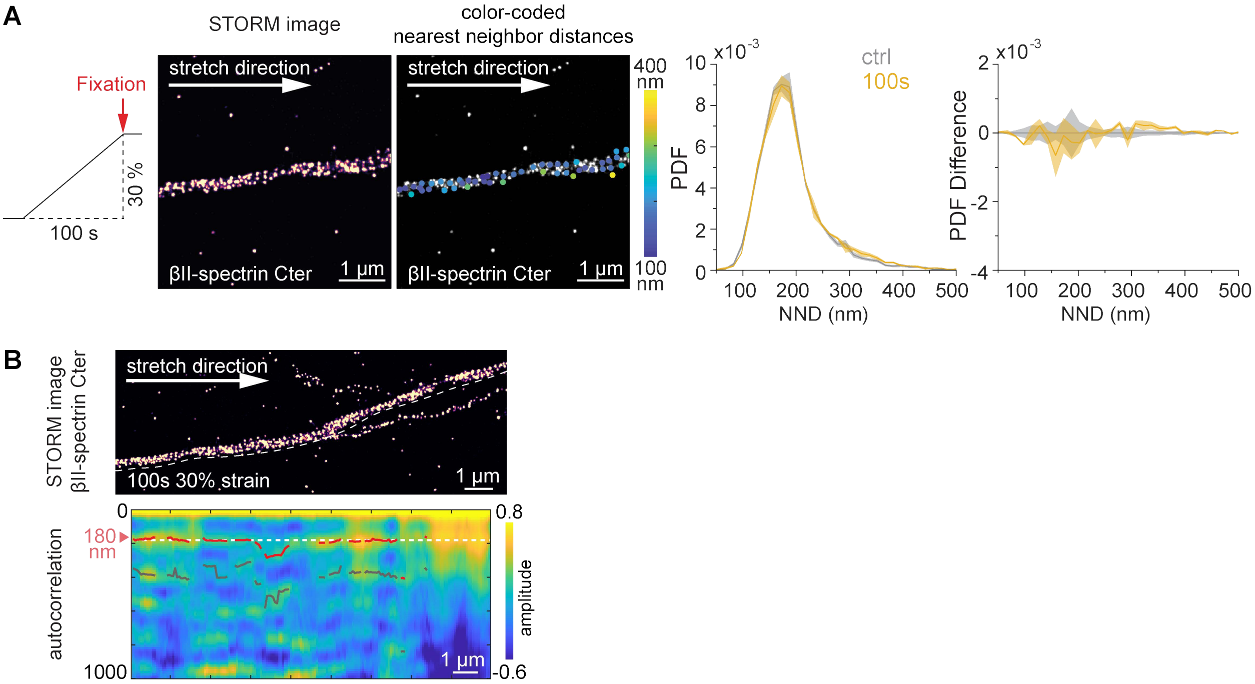


**Supplementary Fig. 4. Slow 100 s strain rate leaves MPS periodicity unchanged.**

**(A)** STORM image of βII-spectrin in axons fixed immediately after 100 s 30% strain (left). Colormap of spectrin NNDs (middle left). Distribution of βII-spectrin NNDs for unstretched (gray) and stretched (yellow) axons (middle right). Fractional change in spectrin cluster NNDs, expressed as difference between stretched and mean of unstretched axons (right). Stretch direction is horizontal (white arrow). Data: mean ± s.e.m. across independent experiments (N = 3 independent experiments; n = 19 fields of view, 10370 clusters). **(B)** STORM images of βII-spectrin (top) and sliding autocorrelation analysis (bottom) for 100 s 30% strain. Autocorrelation maps: x-axis (axon segments), y-axis (lag distance (nm)), color encodes amplitude, detected periodicities (solid red lines), second-order periodicities (gray lines), expected 180 nm MPS period (white dashed line). Stretch direction is horizontal (white arrow).

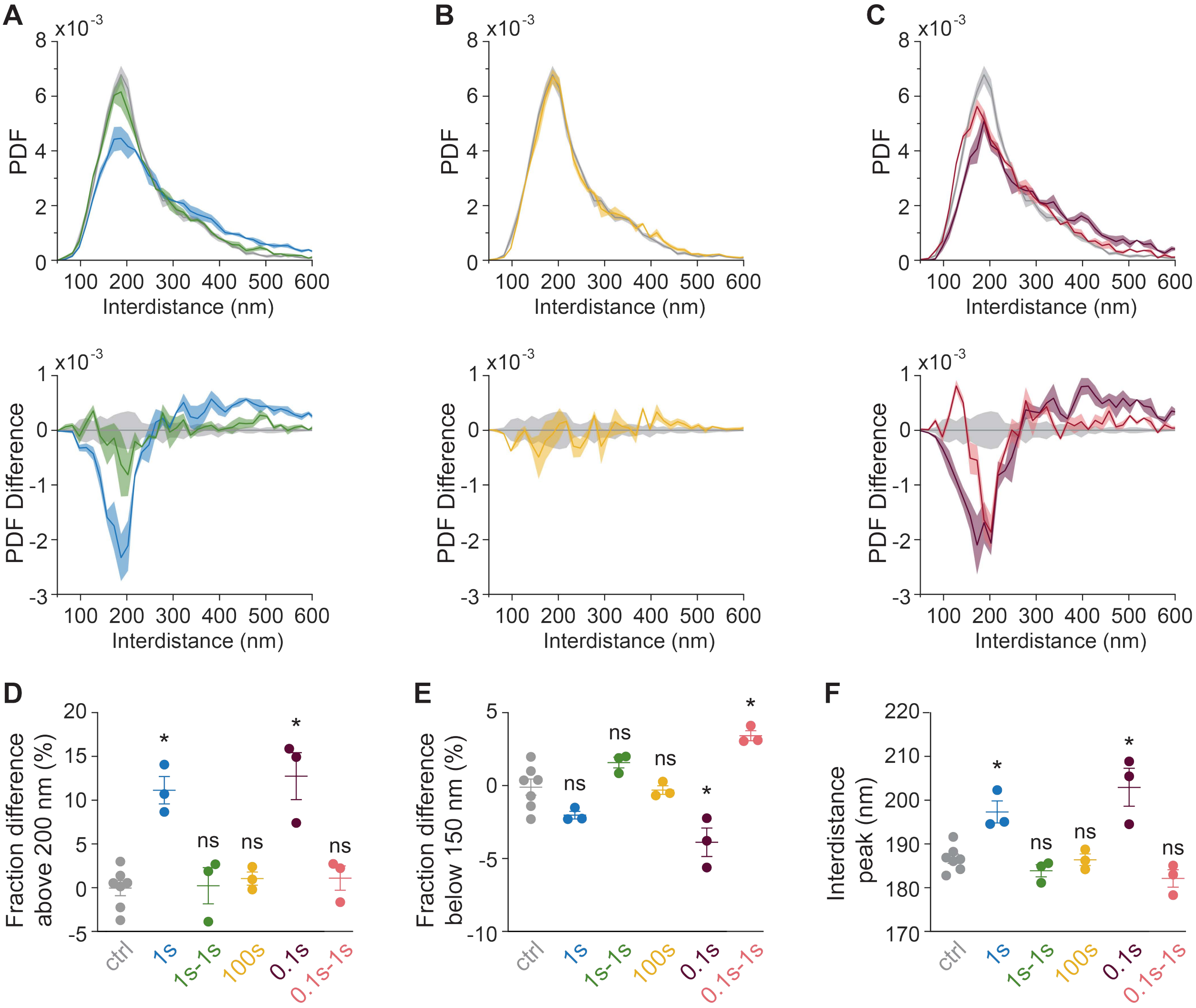


**Supplementary Fig. 5. Interdistances analyses.**

**(A)** Distribution of βII-spectrin interdistances for unstretched axons (gray), axons fixed after 1 s 30% strain (blue) and axons fixed after 1s-1s 30% strain-relaxation (top). Fractional change in spectrin cluster interdistances, expressed as difference between stretched and mean of unstretched axons (bottom). Data: mean ± s.e.m. across independent experiments. Interdistance analysis was performed on the same cells as NND analysis, N and n are indicated in the caption of Fig. 1. **(B)** Same as (A), but for axons fixed after 100 s 30% strain (yellow). Data: mean ± s.e.m. across independent experiments. Interdistance analysis was performed on the same cells as NND analysis, N and n are indicated in the caption of Supplementary Fig. 4. **(C)** Same as (A), but for axons fixed after 0.1 s 30% strain (violet) and after 0.1s-1s 30% strain-relaxation (pink). Data: mean ± s.e.m. across independent experiments. Interdistance analysis was performed on the same cells as NND analysis, N and n are indicated in the caption of Fig. 2. **(D)** Fraction of spectrin cluster interdistances above 200 nm for unstretched (gray), 1 s 30% strain (blue), 1s-1s 30% strain-relaxation (green), 100 s 30% strain (yellow), 0.1 s 30% strain (violet), 0.1s-1s 30% strain-relaxation (pink). Interdistance analysis is consistent with NND analysis, as shown in Fig. 1E and Fig. 2C. P values from Mann-Whitney statistical test: ctrl vs. 1s P value= 0.0167 *; ctrl vs. 1 s-1 s P value=0.8333; ctrl vs. 100 s P value=0.6667; ctrl vs. 0.1 s P value=0.0167 *; ctrl vs. 0.1 s-1 s P value=0.5167. **(E)** Fraction of spectrin cluster interdistances below 150 nm for unstretched (gray), 1 s 30% strain (blue), 1s-1s 30% strain-relaxation (green), 100 s 30% strain (yellow), 0.1 s 30% strain (violet), 0.1s-1s 30% strain-relaxation (pink). Interdistance analysis is consistent with NND analysis, as shown in Fig. 2D. Pvalues from Mann-Whitney statistical test: ctrl vs. 1s Pvalue= 0.1167; ctrl vs.1s-1s Pvalue=0.1167; ctrl vs. 100s Pvalue=0.8333; ctrl vs.0.1s Pvalue=0.0333 *; ctrl vs.0.1s-1s Pvalue=0.0167 *. **(F)** Interdistances peak positions determined from geometric means of lognormal fits to interdistance distributions for each independent experiment for unstretched (gray), 1 s 30% strain (blue), 1s-1s 30% strain-relaxation (green), 100 s 30% strain (yellow), 0.1 s 30% strain (violet), 0.1s-1s 30% strain-relaxation (pink). Interdistance peak positions and NNDs peak positions (Fig. 2E) and yielded similar results. However, the ~10 nm shift to higher values after 1s 30% strain was significant only with interdistance analysis, whereas the ~10 nm shift to lower values after 0.1s-1s 30% strain-relaxation was significant only with NND analysis. Pvalues from Mann-Whitney statistical test: ctrl vs. 1s Pvalue= 0.0167 *; ctrl vs.1s-1s Pvalue=0.1833; ctrl vs. 100s Pvalue>0.9999; ctrl vs.0.1s Pvalue=0.0167 *; ctrl vs.0.1s-1s Pvalue=0.1167.

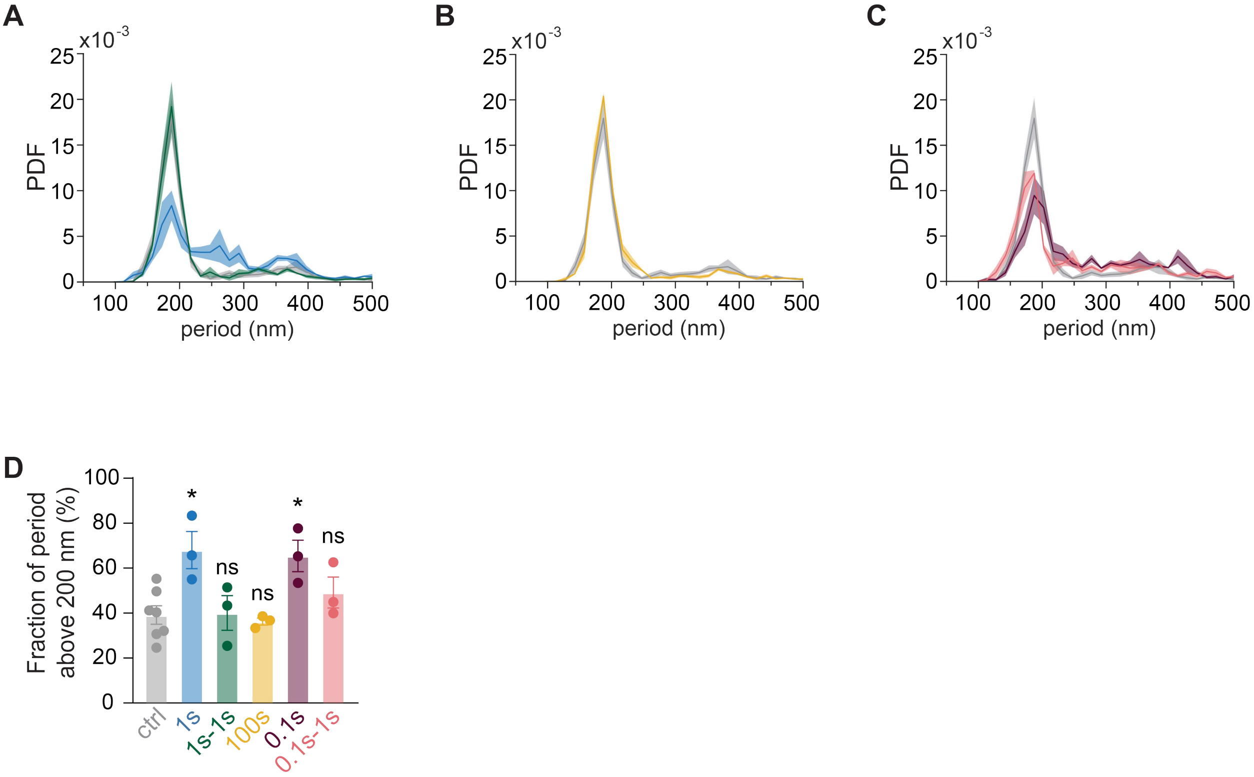


**Supplementary Fig. 6. Additional autocorrelation analyses.**

**(A)** Distribution of βII-spectrin autocorrelation period for unstretched axons (gray), axons fixed after 1 s 30% strain (blue) and axons fixed after 1s-1s 30% strain-relaxation (top). Distributions normalized to probability density function (PDF) and corresponding to mean ± s.e.m per independent experiment. Autocorrelation analysis was performed on the same cells as NND analysis, N and n are indicated in the caption of Fig. 1. **(B)** Same as (A), but for axons fixed after 100 s 30% strain (yellow). The same cells selected for NND analysis are shown. Autocorrelation analysis was performed on the same cells as NND analysis, N and n are indicated in the caption of Supplementary Fig. 4. **(C)** Same as (A), but for axons fixed after 0.1 s 30% strain (violet) and after 0.1s-1s 30% strain-relaxation (pink). Autocorrelation analysis was performed on the same cells as NND analysis, N and n are indicated in the caption of Fig. 2. **(D)** Fraction of periods above 200 nm for unstretched (gray), 1 s 30% strain (blue), 1s-1s 30% strain-relaxation (green), 100 s 30% strain (yellow), 0.1 s 30% strain (violet), 0.1s-1s 30% strain-relaxation (pink). Pvalues from Mann-Whitney statistical test: ctrl vs. 1s Pvalue= 0.0333 *; ctrl vs.1s-1s Pvalue=0.8333; ctrl vs. 100s Pvalue=0.8333; ctrl vs.0.1s Pvalue=0.0333 *; ctrl vs.0.1s-1s Pvalue=0.3833.

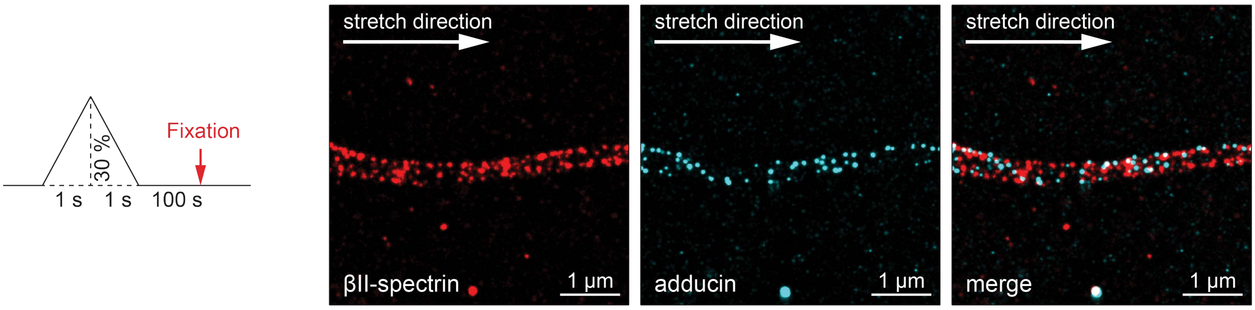


**Supplementary Fig. 7. Adducin partial recovery after relaxation.**

Dual-color super-resolution exchange-PAINT images of βII-spectrin C-terminus (left, red), α-adducin (middle, cyan), and merge (right) in an axon of a DIV6 rat hippocampal neuron subjected to a 30% strain applied over 1 s followed by 1 s relaxation and fixed 100 s after relaxation.

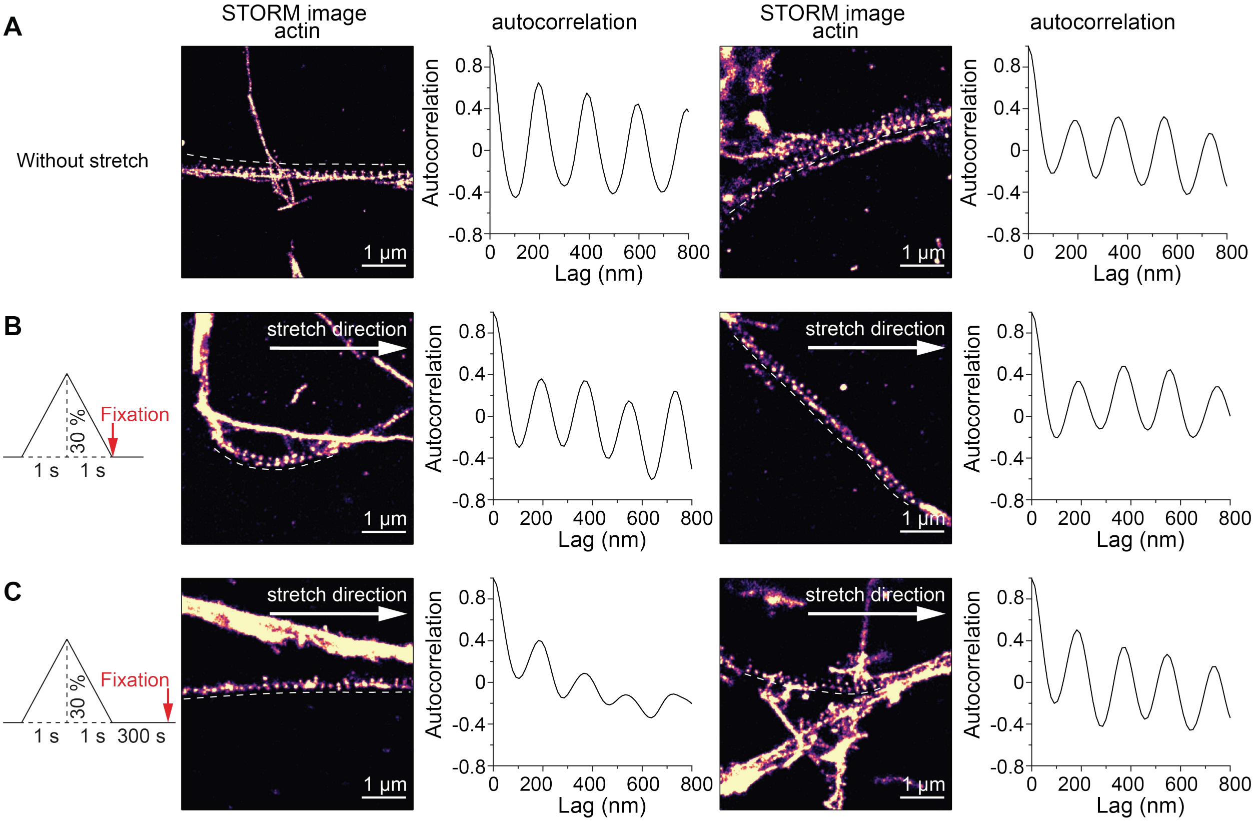


**Supplementary Fig. 8. Actin cytoskeleton periodicity remained intact after 1s-1s 30% strain-relaxation stimuli.**

**(A)** STORM images of axonal actin skeleton in neurons at DIV6 on stretching device in control condition (without stretch). 1D autocorrelation functions of the white dashed line within the STORM image are displayed on the right. Actin filaments were labeled with phalloidin conjugated to Alexa Fluor 647. Stretch direction is horizontal, indicated by a white arrow in the images. **(B)** Same as (A), but for neurons fixed immediately after 1s-1s 30% strain-relaxation. **(C)** Same as (A), but for neurons fixed 300 s after 1s-1s 30% strain-relaxation.

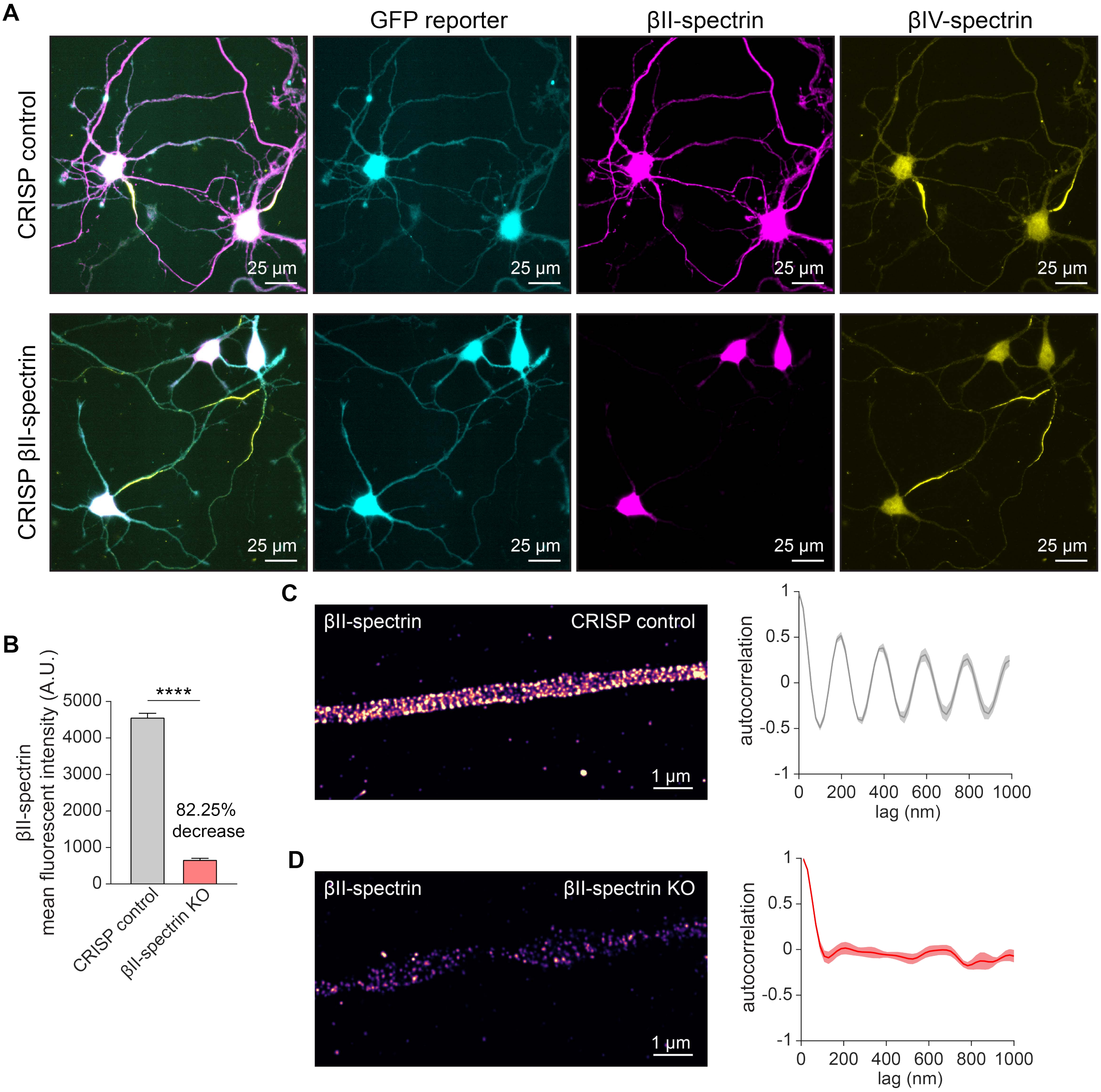


**Supplementary Fig. 9. Validation of the lentiviral CRISPR/Cas9 strategy to knockout βII-spectrin.**

**(A)** Immunofluorescence images of control neurons (top) and βII-spectrin knockout (KO) neurons (bottom) on glass coverslips at DIV6. Neurons were infected with lentiviruses expressing a GFP reporter together with the CRISPR/Cas9 system targeting either a control or a βII-spectrin sequence. Neurons were fixed and immunolabeled for βII-spectrin (magenta) and βIV-spectrin (yellow). **(B)** Quantification of βII-spectrin immunofluorescence intensity, calculated from multiple, randomly selected axonal regions. control: n=112 selected axons from 2 experiments; knockout: n=109 selected axons from 2 experiments. **(C)** STORM images of βII-spectrin in axons of DIV6 control (left) and average autocorrelation functions (right) of βII-spectrin calculated from multiple, randomly selected axonal regions. **(D)** Same as (C), but for βII-spectrin KO neurons.

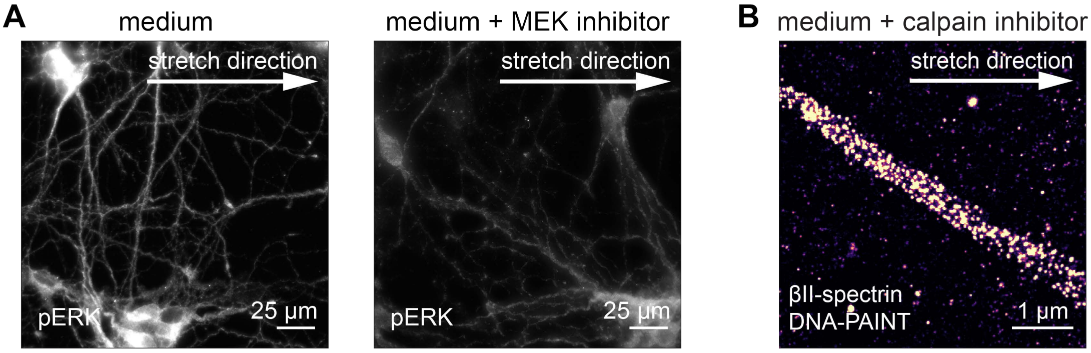


**Supplementary Fig. 10. MEK inhibition reduces mechano-dependent ERK activation, but calpain is not involved in MPS remodeling.**

**(A)** Immunofluorescence images of pERK in DIV6 neurons after 1 s 30% strain followed by 1 s relaxation in neurons in culture medium supplemented with DMSO (left) or with 20 μM U0126 MEK inhibitor (right). Images were acquired with the same imaging parameters. All images have the same fluorescence dynamic range. **(B)** Super-resolution DNA-PAINT image of βII-spectrin C-terminus in axons of DIV6 neurons after 1s-1s 30% strain-relaxation in culture medium supplemented with 10 μM calpain inhibitor MDL 28170.
